# Convergent sleep spindle signatures in bipolar disorder and *Akap11* mutant mice

**DOI:** 10.64898/2026.12.24.776683

**Authors:** Naihua N. Gong, Zixuan Huang, Yixu Wang, Ahmet Asan, Sumaiya Iqbal, Nataliia Kozhemiako, Chenguang Jiang, Zhenglin Guo, Hailiang Huang, Mei-hua Hall, Global Research Initiative on the Neurophysiology of Schizophrenia (GRINS) Consortium, Jun Wang, Shaun M. Purcell, Jen Q. Pan

## Abstract

Bipolar disorder (BP) and schizophrenia (SCZ) share substantial phenotypic, genetic, and symptomatic overlap, which complicates diagnostic separation and can delay effective treatment. Sleep EEG abnormalities are well established in SCZ, but whether BP shares them or shows distinct abnormalities is unclear. We compared sleep macroarchitecture and non-rapid eye movement (NREM) sleep microarchitecture across BP (n = 60), SCZ (n = 59), and healthy controls (HC; n = 85) using overnight high-density EEG. Sleep macroarchitecture was largely preserved in BP relative to HC. BP showed 15 Hz spindle deficits similar to those in SCZ, along with elevated frontal slow sigma power that was absent in both SCZ and HC. This signature reflected longer frontal 11 Hz spindles with altered waveform morphology, as well as an excess of low-amplitude 11 Hz spindles. Strikingly, *Akap11* mutant mice, a genetic model of BP and SCZ risk, showed a similar excess of low-amplitude spindles, supporting a genetic contribution and offering a tractable system for dissecting the underlying circuitry. An elastic net classifier driven primarily by slow spindle measures discriminated BP from HC with high accuracy (held-out AUC up to 0.90) but poorly separated BP from SCZ (AUC 0.63-0.67). Fine-tuning a sleep EEG foundation model improved BP and SCZ discrimination (AUC 0.80-0.86). Together, these findings identify a BP-specific 11 Hz spindle biomarker with a cross-species correlate in a genetic risk model, and demonstrate that a foundation model fine-tuned on a small sample can extract diagnostically relevant sleep EEG information in psychiatric disorders.

## Introduction

Bipolar disorder (BP) is a severe, recurrent mood disorder defined by alternating episodes of mania and depression. Lifetime prevalence of BP type I and type II is ∼0.6% and ∼0.4%, respectively, rising to ∼2.4% when subthreshold presentations are included^1^. BP ranks among the leading causes of disability worldwide, with global incidence, prevalence, and years lived with disability all rising over the last three decades^2^. Like other major psychiatric illnesses, it is highly heritable^3^ and clinically heterogeneous. Current treatments remain only partially effective for a subset of patients^4^. An obstacle to both clinical care and mechanistic understanding is the absence of objective, biologically grounded markers of disease. Diagnosis rests on symptom report and clinical observation, and the considerable overlap of BP with other psychiatric disorders like schizophrenia (SCZ) in genetic risk, symptomatology, and treatment response frequently confounds differential diagnosis^5^. Identifying objective measures that index disease-relevant circuit dysfunction would directly inform both diagnostic separation and development of new treatments.

Sleep disturbance is ubiquitous across psychiatric illness and a core feature of BP, offering a promising biomarker source. Self-reported sleep disruption and actigraphy-derived rest-activity rhythm alterations precede, accompany, and precipitate both manic and depressive episodes, and persist in euthymia^6–9^. Polysomnography, which quantitatively resolves sleep architecture, suggests measures like total sleep time, sleep efficiency, and time in specific stages deviate from healthy controls (HC) during mood states^10^. These differences are largely attenuated in euthymic and treated patients with BP, though results are mixed across studies^10,11^. Beyond sleep macroarchitecture, the microarchitecture of non-rapid eye movement (NREM) sleep provides a quantitative readout of neural circuit function free from many of the confounds of waking behavior, such as active symptoms, effort, or motivation^12–14^. Two hallmarks of NREM sleep measured by overnight electroencephalogram (EEG) are slow oscillations (SOs) and sleep spindles, both of which reflect distinct thalamocortical interactions. Spindles, brief bursts of ∼10-16 Hz activity, arise from reciprocal interactions between the thalamic reticular nucleus and thalamocortical relay neurons. Large-amplitude ∼1 Hz SOs are generated cortically and propagate largely through cortico-cortical connections, with pacing, synchronization, and spatial propagation modulated and shaped by thalamocortical interactions^15–20^. The precise temporal coupling between spindles and SOs supports overnight memory consolidation^13,14,21–23^. Sleep spindle characteristics are furthermore heritable and stable within individuals^24^, making them appealing candidate biomarkers of neurocircuit integrity in psychiatric disease. The existing studies investigating microarchitectural features in BP are limited by very small sample sizes and inconsistent results^11,25,26^. Sleep microarchitecture is therefore a promising but under-studied aspect of BP physiology.

BP and SCZ overlap considerably in symptomatology, genetic liability, and treatment response, and the two are frequently confused early in their course^27–32^. In patients with SCZ, reduced spindle activity is among the most reproducible neurophysiological findings, evident across the illness course and medication conditions. At the circuit level, disrupted spindles are thought to reflect thalamocortical circuit dysfunction in SCZ^12–14,33,34^. As part of the Global Research Initiative on the Neurophysiology of Schizophrenia (GRINS), our recent analysis of a cohort of more than 300 individuals^12,35,36^ has extended this picture into a multidimensional NREM signature encompassing spindle activity and morphology, SO abnormalities, altered SO–spindle coupling, and changes in functional connectivity that are not fully explained by deficits in waking event-related potentials and medication. These sleep EEG measures are jointly predictive of disease status across independent cohorts^12^.

Whether there are specific sleep signatures for BP, and, critically, whether it overlaps with or diverges from the reported SCZ signature, remains largely unexplored. Prior studies of NREM signatures, specifically spindles, in BP have been few, small in size, and inconsistent in direction and magnitude^11,25,26,37^, leaving open the central question of whether NREM sleep can capture features that are either specific to BP or shared across diagnoses. Diagnostic delays carry consequences for both disorders regarding appropriate treatment planning. An objective marker that is unique to BP would be clinically consequential and help guide treatment. Whether such a marker exists in sleep EEG and whether it can be extracted from sample sizes achievable in psychiatric research has not been established.

Recent advances in psychiatric genetics have begun to delineate where BP and SCZ converge at the molecular level. Exome sequencing by the Bipolar Exome (BipEx) collaboration identified *A-Kinase Anchoring Protein 11* (*AKAP11*) as the first replicable risk gene for BP and, when combined with schizophrenia exome data (SCHEMA), as a risk gene shared between the two disorders^28,38,39^. AKAP11 anchors protein kinase A and regulates GSK-3β, the putative target of lithium, linking the gene directly to BP treatment. *Akap11*-deficient mice are thus a strong candidate model of overlapping genetic risk for BP and SCZ. We previously reported that *Akap11* mutant mice had reduced spindle density^40^, similar to what is observed in patients with SCZ. However, whether the *Akap11* mutant mouse sleep physiology relates to BP-specific sleep markers is unclear. If the *Akap11* model has translatable physiological readouts, this would enable mechanistic dissection of the circuitry underlying BP and SCZ sleep markers.

Here, we expand on our previous work in the GRINS study to include patients diagnosed with BP. We leveraged whole night high-density EEG (hdEEG) to characterize NREM sleep in BP, SCZ, and HC. Given the overlap between BP and SCZ, we first asked which features of NREM microarchitecture, with a focus on sleep spindles, are altered in BP compared to both HC and SCZ. We identified a BP-specific NREM signature characterized by increased slow sigma power and changes in 11 Hz spindle waveform and activity, with the observed spindle differences sensitive to the parameters used for spindle detection. To probe the biological basis and translational relevance of this BP-specific signature, we examined NREM sleep in *Akap11* knockout mice and found sleep spindle changes in *Akap11* mutant mice phenocopied those seen in patients with BP. Finally, we tested whether multivariate, sleep EEG–based models can distinguish BP from SCZ, two disorders with extensive phenotypic and biological overlap. Using a pre-trained sleep EEG foundation model, SleepFM^41^, we found that fine-tuning on our relatively small sample size exceeded performance of feature-based classifiers on discriminating between BP and SCZ (AUC 0.80-0.86 versus AUC 0.63-0.67). Together, these analyses point to an objective sleep EEG marker that may distinguish BP from SCZ, its closest clinical and genetic neighbor, along shared dimensions of physiology and genetic risk.

## Methods

### Participant cohort

The Global Research Initiative on the Neurophysiology of Schizophrenia (GRINS) study is an ongoing collaboration involving researchers from Broad Institute, Harvard Medical School, and Columbia University (USA) and Wuxi Mental Health Center (China). For more details on the initiative and study protocol, see Wang et al., 2024^35^. As part of our primary analysis, we assessed sleep in a newly collected cohort of 60 patients with BP and 26 HC (GRINS2.0). To increase the statistical power of our analyses, we selected 59 HC from our first two studies (GRINS1.0)^12,36^, age- and sex-matched to our patients with BP. We included 59 SCZ cases age- and sex-matched to our BP sample from GRINS1.0 (**Table 1A**). The BP sample contains 60 participants rather than 59, because one BP recording initially lacked complete demographic data (age and sex) and was excluded from early analyses; it was included once those data became available. The GRINS1.0 cohort contained more eligible HC and SCZ than our selected group; we selected the above numbers to balance group sizes and reserved the remainder as a held-out set for testing classifiers. The held-out set we used for diagnostic classifier testing consisted of 37 additional patients with BP from the GRINS2.0 cohort, 118 SCZ and 68 HC from GRINS1.0, and 17 additional HC from GRINS2.0 (**Table 1B**). Inclusion and exclusion criteria followed our previously described protocol^35^. All participants took part voluntarily and gave informed consent. The study protocol complied with the Declaration of Helsinki and was approved by the Harvard T.H. Chan School of Public Health Office of Human Research Administration (IRB18-0058) and the Institutional Review Board of Wuxi Mental Health Center (WXMHCIRB2018LLKY003). As previously described^35,36^, all participants completed three visits: an eligibility visit, a clinical assessment visit, and an overnight sleep EEG recording visit. Diagnoses of BP and SCZ were confirmed using the Structured Clinical Interview for DSM Disorders (SCID); control subjects were screened by a psychiatrist and confirmed free of major mental disorder. Clinical assessments, including Structured Clinical Interview for DSM Disorders (SCID), Positive and Negative Syndrome Scale (PANSS), Young Mania Rating Scale (YMRS), and Hamilton Depression Rating Scale (17-item; HAM-D-17), were administered by trained psychiatrists at Wuxi Mental Health Center within one week of the sleep EEG recording.

**Table 1.** Study cohorts.

| **A.** Primary analysis cohort. |  |  |  |  |  |  |
| **Cohort** | **Diagnosis** | **Age (mean)** | **Age (SD)** | **Males** | **Females** | **Total n** |
|---|---|---|---|---|---|---|
| GRINS2.0 | Bipolar | 30.7 | 6.47 | 27 | 33 | 60 |
| GRINS1.0 | Control | 30.9 | 6.09 | 33 | 26 | 59 |
| GRINS2.0 | Control | 32.1 | 5.42 | 15 | 11 | 26 |
| GRINS1.0 | Schizophrenia | 30.9 | 6.5 | 29 | 30 | 59 |
| **B.** Held-out test cohort. |  |  |  |  |  |  |
| **Cohort** | **Diagnosis** | **Age (mean)** | **Age (SD)** | **Males** | **Females** | **Total n** |
| GRINS2.0 | Bipolar | 29.7 | 6.7 | 21 | 16 | 37 |
| GRINS1.0 | Control | 37 | 5.54 | 41 | 27 | 68 |
| GRINS2.0 | Control | 27.7 | 5.17 | 6 | 11 | 17 |
| GRINS1.0 | Schizophrenia | 36.3 | 6.93 | 73 | 45 | 118 |
| **C.** Held-out test cohort, age- and sex-matched BP and SCZ subset. |  |  |  |  |  |  |
| **Cohort** | **Diagnosis** | **Age (mean)** | **Age (SD)** | **Males** | **Females** | **Total n** |
| GRINS2.0 | Bipolar | 29.7 | 6.7 | 21 | 16 | 37 |
| GRINS1.0 | Schizophrenia | 30.6 | 5.8 | 21 | 16 | 37 |

### EEG data acquisition

hdEEG data were acquired as in our prior two studies^12,35,36^. Briefly, participants were introduced to the recording environment, electrode cap, and conductive paste in advance to acclimate them to the procedure, and were asked to bathe and wash their hair the night before the scheduled recording. EEG recordings were performed in a room at the sleep medicine center. We used a customized 64-channel EasyCap and the BrainAmp Standard recorder (Brain Products GmbH, Germany) at a 500 Hz sampling rate, with the left clavicle electrode as ground and forehead electrode as the recording reference. Vertical electrooculogram was recorded from the lower orbit of the left eye, and horizontal electrooculogram from electrodes placed 1 cm from the outer corner of each eye. Electrode impedances were kept below 10 kOhm. Overnight recordings were monitored by a researcher in an adjacent room and typically stopped after the participant was fully awake.

### Sleep EEG analysis

All sleep EEG analyses were completed with Luna (v1.6.5), an open-source C++-based software (https://zzz-luna.org/luna/).

#### Automated sleep staging

We utilized the POPulation-level Sleep Stager (POPS) to perform automated sleep staging as previously described^42^. Briefly, the generic single-channel staging model was trained on 3,276 individuals from six NSRR cohorts (CHAT, CCSHS, CFS, MESA, MrOS, and SHHS) using central EEG channels (C3-M2 or C4-M1). For each epoch, EEG signals were resampled, filtered, and used to compute spectral power (absolute and relative), Hjorth parameters, permutation entropy, and fractal dimension, from both original and time-normalized signals. These features were reduced via principal component analysis, temporally smoothed over multiple time windows to capture both rapid and slower sleep-stage dynamics, and combined into a final feature set of 113 features per epoch. A Light Gradient-Boosting Machine (LightGBM) classifier, trained with class weights reflecting the natural imbalance across sleep stages, was used to predict the probability of each of five stages (N1, N2, N3, REM, wake) per epoch.

We generated independent predictions from C3-M2 and C4-M1 for each participant and combined them by selecting, for each 30-second epoch, whichever channel yielded the higher-confidence stage prediction, defined as the maximum posterior probability across the five candidate stages. Model parameters (feature means, standard deviations, and PCA components) derived from training were saved and applied to project new data into the same feature space at prediction time, with outlier values (>4 SD from the training mean) set to missing.

#### EEG pre-processing

Signals were re-referenced to the contralateral mastoid channel, resampled to 200 Hz, and bandpass filtered between 0.3 and 45 Hz using a Kaiser-windowed FIR filter (ripple 0.01, transition width 0.5 Hz). The filtered recording was then processed separately for N2 and N3 epochs using an identical artifact-rejection pipeline in each case. Recordings retaining fewer than 10 epochs of that stage were excluded from the corresponding analysis. Bad channel-epoch pairs were then identified by comparing Hjorth parameters within each epoch across channels, flagging deviations beyond 2 SD. Channels flagged in more than 30% of epochs were treated as bad for the full recording. All flagged data, i.e. both isolated bad channel-epoch pairs and entirely bad channels, were then reconstructed by spherical spline interpolation from the remaining good neighboring channels using standard 64-channel coordinates. Following interpolation, outlier detection was repeated within each channel across epochs, applied iteratively twice at a 4 SD threshold; any epoch retaining a flagged channel at this stage was discarded.

#### Spectral power

Spectral power was estimated for the frequency range between 0.5 and 30 Hz by Welch’s method. For each 30-second epoch, power spectra were estimated by fast Fourier transform within 4-second segments (0.25 Hz spectral resolution) windowing with a Tukey (50%) taper. Segments overlapped by 50%, and power was averaged across all segments per epoch. Epoch-wise power was averaged across all epochs.

#### Spindle detection

Spindles were detected using a complex Morlet wavelet transform with center frequencies of 11 Hz (slow) and 15 Hz (fast) as previously described^24^, each with 12 cycles. Wavelet coefficient outliers underwent winsorization at 0.1% prior to thresholding. Based on temporally smoothed (window duration = 0.1 seconds) wavelet coefficients, spindles were defined as events exceeding 1) a primary amplitude threshold (th_C_) above the whole signal mean for at least 0.3 seconds at the spindle core and 2) a lower secondary threshold (th_2_) at flanking regions (see main text for threshold values used in our study). Spindles were retained if they lasted at least 0.5 seconds for the entire spindle. We additionally applied a quality filter, where q, defined as the ratio of relative enrichment of sigma band power versus the comparable relative enrichment in power across theta and beta bands, was required to exceed 0.3. For spindles that passed QC, we derived density (count per minute), peak-to-peak amplitude, integrated spindle activity (i.e., sum of the normalized wavelet coefficients in the spindle interval), duration, full-width duration at half maximum (FWHM), observed frequency, and intra-spindle frequency change or chirp.

#### Spindle morphology analysis

To directly examine the peak-locked spindle waveform, each detected spindle within individual was time-locked to its maximum peak. The time-locked events were averaged across all detected events for a single individual and subsequently averaged by group. Peak-locking was applied in parallel to both the raw and the sigma-bandpassed EEG signals. To quantify precisely where along the spindle waveform BP, HC, and SCZ diverged, we applied a Hilbert transform to the sigma bandpassed signals to extract the continuous magnitude envelopes for the slow sigma (10-13.5 Hz) and fast sigma (13.5-15 Hz) bands, using a 1 Hz transition window and 0.01 ripple. The time-locked magnitude envelopes were evaluated across a ±1 second window from the peak.

#### Spindle-conditioned spectral analysis and periodic/aperiodic decomposition

To determine whether the elevated slow sigma activity in BP reflected genuine narrowband oscillatory activity rather than broadband aperiodic shift, and whether it was separable from discretely detected spindles, we performed a three-way conditional spectral analysis applied to preprocessed N2 and N3 epochs. Recordings were re-epoched into 4-second epochs to better match the timescale of individual spindle events. Two complementary spectral decompositions were then applied to identical epoch sets. First, we estimated spectral power using Welch’s method as above. Second, periodic and aperiodic components were separated using Irregular-Resampling Auto-Spectral Analysis (IRASA)^43^, which exploits the fact that non-integer resampling shifts narrowband oscillatory peaks in frequency while leaving scale-free 1/f-like activity comparatively unchanged; the geometric mean of spectra across paired up- and down-sampled versions of the signal therefore isolates the aperiodic component, with the periodic component recovered by subtraction. IRASA was run over the same 0.5–30 Hz range in dB units, using resampling factors from 1.05 to 1.95 in 0.05 increments, with underlying Welch estimates computed on 2-second segments with 1-second overlap to accommodate the shortened epoch length. IRASA estimates were summarized by the median across segments and epochs. Slow spindles centered at 11 Hz were then detected as described above, and both spectral analyses were repeated under two complementary epoch masking conditions: 1) retaining only epochs overlapped by at least one detected 11 Hz spindle, and 2) excluding all such epochs.

#### Direct sample-level assessment of wavelet coefficient power

To assess background slow sigma activity independent of epoch removal, we performed direct sample-level analysis of raw wavelet coefficients. Spindle detection and wavelet coefficient extraction were performed for the FT7 channel as described above. Raw continuous coefficients were explicitly extracted, from which mean coefficient power was calculated and evaluated for both spindle-containing epochs and non-spindle epochs.

#### SO detection

Slow oscillations were detected following the criteria described in Kozhemiako et al.^12^ The EEG signal was bandpass filtered between 0.3 and 4 Hz, and zero-crossings of the filtered trace were identified. A candidate event was retained if the interval from the preceding zero-crossing to the negative peak fell between 0.3 and 1.5 s, and the interval from the negative peak to the following zero-crossing (i.e., the positive-going transition) did not exceed 1 s. Two amplitude criteria were applied in parallel, following Djonlagic et al.^44^ Under an absolute threshold, events were retained only if the negative peak exceeded –40 µV and the peak-to-peak amplitude exceeded 75 µV. Under an adaptive, relative threshold — our default criterion — events were retained only if both the negative peak and peak-to-peak amplitude exceeded twice the individual- and channel-specific mean. For each channel, we computed SO density (events per minute), along with the mean negative-peak amplitude, peak-to-peak amplitude, duration, and negative-peak upward slope across detected events.

#### Spindle/SO temporal coupling

We identified slow and fast spindles that overlapped a detected SO within the same channel; the proportion of spindles overlapping an SO was recorded as a gross index of SO/spindle coupling (”overlap”). To characterize coupling more precisely, we estimated the instantaneous phase of the SO using a filter-Hilbert approach (bandpass filtered between 0.5 and 4 Hz) and recorded the SO phase at each spindle’s peak (the point of maximal peak-to-peak amplitude). For each channel, we computed the circular mean SO phase at spindle peak, and, to assess coupling consistency, an inter-trial phase clustering metric (”magnitude”). Following Djonlagic et al.^44^, we generated a null distribution for both metrics by randomly shuffling spindle peak locations 1,000 times, preserving the total number of spindles and SOs, and, for the magnitude metric, the gross overlap between them. This controlled for coupling differences that could otherwise arise from group differences in spindle or SO density alone. Final coupling metrics were expressed as Z-scores, normalizing each observed statistic against the mean and SD of its null distribution.

#### Functional connectivity

Functional connectivity between channels was assessed using the phase slope index (PSI)^45^, which is based on the imaginary part of coherence and is therefore relatively insensitive to spurious connectivity arising from volume conduction. PSI quantifies how the phase delay between two signals changes as a function of frequency and is inherently directional: a positive PSI for a channel pair (A, B) is consistent with A temporally preceding B, whereas a negative value implies A lags B, providing an index interpretable as directional information flow. We estimated PSI for all channel pairs across N2 or N3 sleep, using a 5 Hz sliding window advanced in 1 Hz steps from 3 to 20 Hz (e.g., the estimate centered at 3 Hz reflects the phase-difference slope across 0.5-5.5 Hz). Net PSI was additionally computed for each channel as the sum of its pairwise PSI values with all other channels, indexing whether a channel is, on balance, a net sender or recipient of directional influence.

#### Mouse EEG recordings

EEG implantation and recording procedures were previously described in Herzog et al.^40^ Analysis detail followed methods described in Asan et al.^46^ Briefly, wild-type, *Akap11^+/-^*, and *Akap11^-/-^* mice (12 male mice / group) at 6- to 12-weeks of age were anesthetized with isoflurane and implanted with a prefabricated EEG/EMG headmount (#8201-SS, Pinnacle Technology) secured to the skull with four intracranial screw electrodes (#8403, Pinnacle Technology). Frontal and parietal recording electrodes were placed at +1.5 AP, 1.5 ML to Bregma and -1.5 AP, 2.0 ML to Bregma, respectively, and reference and ground electrodes were placed bilaterally over the cerebellum (-1 AP, 2 ML to Lambda). Mice recovered for at least one week prior to EEG recording. Following recovery, mice were tethered to the recording system and habituated for at least 3 hours before testing. EEG was recorded continuously from freely moving mice for 3-5 days, split into 12-hour light periods and 12-hour dark periods. Sleep stages (wake, NREM, REM) were scored in 10-second epochs using a Light Gradient Boosting Machine (LightGBM) classifier, and spindle detection was performed in Luna as described above. Spindles were detected at four different spindle frequencies (centered at 9 Hz, 11 Hz, 13 Hz, and 15 Hz), using the whole signal median rather than mean for thresholding. We report results from frontal electrode recordings in the light phase.

### Machine learning classifier construction

#### Feature-based classifiers

##### Feature selection

We selected features that were significantly different between groups (BP and HC or BP and SCZ) to train our downstream feature-based classifiers. We utilized features across N2 and N3 from 10 channel regions, and 115 EEG measures spanning absolute and relative classical band power, connectivity (as measured by net PSI), 11 Hz and 15 Hz spindle measures at two detection thresholds (default and low threshold), SOs, and spindle/SO coupling. Because BP and SCZ subjects were recorded in two temporally distinct cohorts (GRINS1.0 and GRINS2.0), BP versus SCZ differences could partly reflect cohort effects. We therefore used HC, present in both cohorts, to estimate the cohort effect for each feature. A BP versus SCZ difference was retained only if it was not accompanied by a significant HC cohort difference in the same direction, or if it opposed or exceeded the cohort effect in magnitude. This conservative criterion excluded features whose BP versus SCZ difference could be explained by cohort.

##### Elastic net logistic regression

Prior to modeling, each EEG feature was residualized on age and sex within the relevant training set. Outliers were winsorized at ±3 SD of the training mean. Features correlated above r = 0.9 (caret::findCorrelation) were pruned, and near-zero-variance features were dropped. For feature selection, we applied cross-validated elastic net logistic regression (glmnet), with α tuned across a grid from 0 to 1 in steps of 0.1 and the penalty set at λ_1_SE. Fold assignments in cross-validation were held constant across α values (seed 123). Selected features were z-scored and entered into a final Firth penalized logistic regression (logistf, pl = FALSE), which was used to guard against quasi-complete separation given the small BP sample. Internal performance was estimated by 10-fold cross-validation repeated 10 times (caret, ROC metric). Held-out predictions were generated by imputing missing values to the training median, winsorizing to training-derived limits, and standardizing to training means and SDs before applying the fitted model.

#### Sleep foundation model (SleepFM)

As an alternative to feature-based classification of BP versus SCZ, we applied SleepFM^41^, a transformer-based foundation model pretrained on over 585,000 hours of overnight polysomnography from more than 65,000 participants, to our data in three ways: 1) zero-shot analysis of its frozen embeddings, 2) transfer learning through linear probing of frozen embeddings, and 3) fine-tuning of selected transformer layers. Whole-night EEG/EOG recordings (channels F3, F4, C3, C4, O1, O2, and bilateral EOG) were bandpass filtered (0.3-45 Hz) and tiled into non-overlapping 5-minute chunks (the native input unit on which SleepFM was pretrained: 60 patches of 5 s each), without restriction to a particular sleep stage.

##### Zero-shot analysis of frozen embedding

Each subject’s per-chunk embeddings from the frozen SleepFM backbone (128-dimensional) were mean-pooled into a single subject-level vector. No model was fit to diagnosis. First, we computed Euclidean distance and cosine similarity between the embeddings of every pair of subjects, separately for within-SCZ, within-BP, and between-group (BP-SCZ) pairs. Because raw cosine similarity is dominated by a mean direction shared across subjects, we mean-centered prior to computing this. To test whether BP and SCZ were farther apart than expected from individuals within their own respective groups, for each metric, we compared the mean between-group value and the average of the two within-group means against a null distribution generated by permuting diagnosis labels across subjects 5,000 times (two-sided). Second, we applied k-means clustering (k=2; 50 random initializations; Euclidean distance) to the unscaled BP and SCZ embeddings and quantified agreement between cluster assignment and diagnosis with the adjusted Rand index (ARI), with significance assessed by permuting diagnosis labels against the fixed clustering 5,000 times. Clustering stability was assessed across 20 random seeds, and a sensitivity analysis was repeated on standardized embeddings.

##### Transfer learning through linear probing of frozen embeddings

Subject-level, 128-dimensional embedding vectors described above were mean-pooled into a single subject-level vector and classified with L2-regularized logistic regression. The regularization strength was selected by nested cross-validation (an inner 4-fold grid search within each outer training fold, scored by ROC-AUC) rather than by the outer fold itself, to avoid leakage. Performance was assessed by 5-fold cross-validation on the primary BP/SCZ analysis set (BP, n=60; SCZ, n=59; fold assignment stratified by diagnosis) and by scoring an independent, diagnosis- and cohort-matched held-out population never used in model development or hyperparameter selection.

##### Fine-tuning of selected transformer layers

SleepFM’s backbone (4.83 million parameters) comprises a patch embedding (87,208 parameters), a spatial pooling module (593,024), fixed sinusoidal position encoding (no parameters), a six-layer transformer encoder (593,024 parameters per layer; 3.56 million total), and a temporal pooling module (593,024). The 6-layer transformer encoder was split into a frozen prefix (patch embedding, spatial pooling, positional encoding, and the 6-N layers) and a trainable suffix (the last N transformer layers plus temporal pooling), for N = 1-6, where N = 6 corresponded to fine-tuning the entire transformer encoder. The trainable suffix therefore contained (N + 1) x 593,024 parameters, from 1.19 million (N = 1) to 4.15 million (N = 6) trainable parameters in total. Patch embedding, spatial pooling, and positional encoding remained frozen at every depth. A diagnosis classification head (a single linear layer) was trained on the trainable suffix’s pooled output using binary cross-entropy loss. Models were trained with AdamW (backbone learning rate 1e-4; head learning rate 1e-3 x √(batch size / 256), i.e. 5e-4 at batch size 64; weight decay 5e-2; gradient clipping at norm 1.0; dropout 0.1 in trainable layers; batch size 64) under a cosine-annealed learning-rate schedule decaying to 1e-6 for up to 50 epochs, with the epoch retained selected by best subject-level validation ROC-AUC. For each unfreeze depth, models were trained with 5-fold cross-validation followed by a final refit on the full training set, then scored on the same held-out population used for the frozen probe. To assess robustness to training stochasticity, this entire procedure (N = 1-6) was repeated across 5 random seeds per unfreeze depth (30 model fits total). Because the number of trainable parameters was large relative to the training set, the held-out AUCs and cohort-bias checks described below, rather than training or cross-validated performance, served as the primary safeguard against overfitting.

##### Cohort-bias assessment

To test whether diagnostic performance was driven by technical differences associated with the cohorts rather than disease status, we scored the held-out HC subjects (who carry no diagnosis label) through each trained checkpoint and compared their predicted scores across the two source cohorts (GRINS1.0 vs. GRINS2.0). Cross-cohort separability was quantified as the ROC-AUC of these control scores by cohort of origin, and score distributions were additionally compared with a two-sided Mann-Whitney U test. This cohort-bias check was performed for both the linear probe of frozen embeddings and every fine-tuned model (all six unfreeze depths by all training seeds).

##### Age- and sex-matched held-out analysis

BP and SCZ subjects did not differ in age or sex in the training set (**Table 1A**), but in the held-out population, SCZ subjects were older than BP subjects (**Table 1B**). To test whether held-out classification depended on demographic differences, we repeated held-out evaluation for linear probing and fine-tuning in an age- and sex-matched subset. Each held-out BP subject (n = 37) was paired, without replacement, with one held-out SCZ subject of the same sex, choosing a set of pairs that minimized the total absolute age difference. The same 37 pairs were used for every model (**Table 1C** for demographics). Held-out ROC-AUC was recomputed on the 74 matched subjects for the linear probe and for each fine-tuning depth (across 5 random seeds per depth).

### Statistical analysis

All statistical analyses were performed using R version 4.3.1 unless otherwise specified below.

#### Group differences and multiple test correction

Group differences were estimated using General Permutation-based Association (GPA) models in Luna using sex and age as covariates.

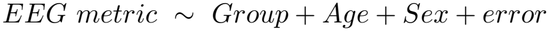

Standardized beta values for the group term were reported to reflect effect size. Outlier values for EEG metric were defined as those exceeding 3 SD from the mean and were removed prior to analysis unless otherwise indicated. For measures across multiple channels, differences were reported for each channel. To control for multiple testing across EEG channels, we used a permutation-based method to calculate family-wise error-corrected empirical p-values. We used the Freedman-Lane permutation procedure to account for age and sex as covariates^47^. To preserve the correlation structure among channels, the exact same set of 10,000 permutation draws was reused across all channels for the group predictor. Adjusted p-values were derived by comparing each channel’s observed test statistic against the null distribution of the maximum absolute test statistic across all channels within each permutation replicate.

#### POPS stager performance versus manual staging

POPS performance was evaluated against manual staging using epoch-level kappa and stage-by-stage F1 scores.

#### Group comparisons of variance in macroarchitecture features

Variance was compared between groups using the Brown-Forsythe test to account for skewed distributions. To adjust for age and sex, each measure was first regressed on age and sex in the pooled sample of BP and HC, and the Brown-Forsythe test was applied to the residuals. P-values were FDR-adjusted for multiple comparisons within each family of measures (whole-night macroarchitecture, stage duration, and stage percentage). Standard deviations and standard deviation ratios are reported on non-residualized values.

#### Akap11 mouse spindle density comparisons

*Akap11^+/+^*, *Akap11^+/-^*, and *Akap11^-/-^* mice were compared. Linear regression models were utilized to estimate genotype differences in spindle density at the four spindle frequencies at the frontal channel during NREM sleep in the light phase. To control for multiple comparisons, p-values were FDR-adjusted.

#### SleepFM BP vs SCZ prediction scores and EEG feature correlation

Per-chunk diagnostic scores were generated by the fine-tuned SleepFM model with the last three transformer layers unfrozen. Each chunk score corresponded to one 5-minute window of whole-night EEG. Band power was computed for the same 5-minute windows using Luna. Because each participant contributes multiple windows across one recording, we used repeated measures correlation to estimate within-person associations between prediction scores and band power. P-values were FDR-adjusted across six EEG channels and eight frequency bands.

## Results

Whole night hdEEG sleep was recorded from wave 1 of the GRINS2.0 cohort, which consisted of 60 patients with diagnosed BP and 26 HC. We included 59 patients with SCZ and 59 HC from our previous studies^12,35,36^, hereafter termed GRINS1.0. Both SCZ and HC individuals from GRINS1.0 were age- and sex-matched to the BP patients (**Table 1A**).

### Automated sleep stager performs similarly to inter-human raters

To streamline our analytic workflow, we first set out to validate the performance of our population-level automated staging algorithm (POPulation-level Sleep Stager, or POPS) for adult populations (see Methods). We applied POPS to the 59 HC and 58 SCZ GRINS1.0 individuals that had existing manual sleep staging. Three-stage and five-stage epoch-level kappas between automated and manual staging were a median of 0.76 (IQR 0.70-0.83) and 0.72 (IQR 0.66-0.77), respectively (**Supplementary Table 1A**), comparable to ranges previously reported between inter-human raters^48,49^. By sleep stage, POPS performance was highest for N2 and N3 (median F1 0.85 and 0.86, respectively) and lowest for N1 (median F1 0.25) (**Supplementary Table 2A**). Both five- and three-stage kappas were lower in SCZ compared to HC (median kappa 0.68 vs 0.74, p < 0.001, in five-stage concordance; **Supplementary Table 1B, C; Supplementary Figure 1A**), indicating POPS staging was less concordant with manual staging in SCZ. This effect was reiterated at the stage level, where POPS performance was consistently lower in SCZ compared to HC for all sleep stages except for wake (**Supplementary Table 2B, C; Supplementary Figure 1B**). Lower agreement between POPS and manual staging is not necessarily indicative of diminished automated stager performance in SCZ, as altered sleep physiology may make conventional stage boundaries less distinct. There is precedent for this: manual inter-scorer agreement differs across clinical populations, reflecting the ambiguity of sleep staging in disease conditions^50,51^. However, without multiple manual scorings per recording, we are unable to directly determine whether the reduced concordance observed in SCZ reflects automated stager performance, manual scoring, or both, and we interpret the SCZ difference with caution. Overall, these analyses supported utilizing POPS in stage specific analyses, and our subsequent analyses are based on measures derived from automated POPS-staging.

### Sleep fragmentation and REM stage duration track manic symptom severity

Prior work links more severe mood symptoms in BP to changes in sleep macroarchitecture^10^. Participants with the most extreme symptoms may therefore show real physiologic deviations, but extreme values could additionally drive cohort-level effects on their own. We therefore included all participants in the primary analyses, and as sensitivity analyses, excluded values >3 SD from the mean. We correlated total sleep duration, fragmentation, efficiency, and stage features with mania and depression severity (Young Mania Rating Scale YMRS; 17-item Hamilton Depression Rating Scale, HAM-D-17) within our BP cohort. Higher YMRS scores were significantly associated with increased wake after sleep onset (WASO) and sleep fragmentation index, and decreased sleep maintenance efficiency (**Supplementary Figure 2A**), directionally consistent with previous findings^6,10,52^. REM stage duration was negatively correlated with YMRS score (**Supplementary Figure 2B**), consistent with meta-analytic evidence of reduced REM in acute mania^10^. All of these associations were driven by one individual who had the highest YMRS of 41. Removing outliers that were more than 3 SD from the mean flagged this individual and resulted in null results for all associations. HAM-D-17 scores were not correlated with any macroarchitecture or sleep stage measure (**Supplementary Figure 2C, D**). Our observed mania associations may reflect physiologic deviations that accompany mood extremes, but should be considered hypothesis-generating until replicated in larger cohorts spanning a broader range of mania severity.

### Variability in sleep macroarchitecture measures is increased in BP compared to HC

Because macroarchitecture may vary with mood state, we asked whether there was increased between-person variability in BP compared to HC. BP showed greater variability for several measures compared to HC (**Table 2**). The clearest differences were in REM latency (SD ratio BP/HC = 1.65, FDR-adjusted p-value = 0.004), N3 and REM duration (1.57, FDR-adjusted p-value = 0.002; 1.50, FDR-adjusted p-value = 0.002, respectively, for duration in minutes) and percentage of sleep time (1.33, FDR-adjusted p-value = 0.015; 1.31, FDR-adjusted p-value = 0.015, respectively). Percent of sleep time spent in N2 additionally had significantly increased variability in BP (1.69, FDR-adjusted p-value = 0.015). These effects remained significant even with outlier removal.

**Table 2.** Variance in sleep macroarchitecture, BP versus HC.

| **Measure** | **n HC** | **n BP** | **SD HC** | **SD BP** | **BP:HC SD ratio** | **Brown-Forsythe p** | **FDR-adj. p** |
|---|---|---|---|---|---|---|---|
| Total sleep time (min) | 85 | 60 | 61.9 | 103.9 | 1.68 | 0.086 | 0.150 |
| Sleep period time (min) | 85 | 60 | 54.7 | 99.3 | 1.82 | 0.032 | 0.088 |
| Time in bed (min) | 85 | 60 | 48.9 | 97.6 | 1.99 | 0.093 | 0.150 |
| Wake after sleep onset (min) | 85 | 60 | 38.1 | 41.0 | 1.08 | 0.709 | 0.780 |
| Sleep efficiency (%) | 85 | 60 | 10.6 | 13.3 | 1.26 | 0.910 | 0.910 |
| Sleep maintenance efficiency (%) | 85 | 60 | 8.7 | 11.8 | 1.35 | 0.371 | 0.454 |
| Sleep onset latency (min) | 85 | 60 | 25.1 | 29.2 | 1.16 | 0.209 | 0.287 |
| REM latency (min) | 84 | 59 | 44.3 | 73.0 | 1.65 | <0.001 | 0.004 |
| Sleep fragmentation index | 85 | 60 | 0.032 | 0.064 | 2.00 | 0.096 | 0.150 |
| Number of NREM cycles | 85 | 60 | 1.0 | 1.4 | 1.43 | 0.015 | 0.080 |
| Mean NREM cycle duration (min) | 85 | 60 | 21.4 | 35.7 | 1.67 | 0.032 | 0.088 |
| N1 duration (min) | 85 | 60 | 9.8 | 10.7 | 1.10 | 0.863 | 0.914 |
| N2 duration (min) | 85 | 60 | 46.1 | 62.1 | 1.35 | 0.050 | 0.084 |
| N3 duration (min) | 85 | 60 | 30.2 | 47.4 | 1.57 | <0.001 | 0.002 |
| REM duration (min) | 85 | 60 | 29.5 | 44.2 | 1.50 | <0.001 | 0.002 |
| Wake duration (min) | 85 | 60 | 52.9 | 60.9 | 1.15 | 0.914 | 0.914 |
| N1 percentage (%) | 85 | 60 | 2.6 | 2.8 | 1.07 | 0.979 | 0.979 |
| N2 percentage (%) | 85 | 60 | 8.8 | 14.9 | 1.69 | 0.010 | 0.015 |
| N3 percentage (%) | 85 | 60 | 7.5 | 10.0 | 1.33 | 0.011 | 0.015 |
| REM percentage (%) | 85 | 60 | 6.9 | 9.1 | 1.31 | 0.011 | 0.015 |

In contrast, there were few group differences in average macroarchitecture measures between BP and HC. Average total sleep time and fragmentation measures like wake after sleep onset (WASO) and sleep efficiency were unchanged in BP compared to HC (**Supplementary Figure 3A**), similar to what we previously observed in SCZ versus HC. Sleep onset latency, REM latency, and number of NREM cycles were not significantly different in BP vs HC (**Supplementary Figure 3A**). Time in bed and sleep period time (the interval from sleep onset to final awakening, which is not dependent on recording start and end times) were both significantly longer in BP than HC only after >3 SD outlier removal (**Supplementary Figure 3A**). Among stage-level measures, BP had reduced N1 minutes and more wake minutes compared to HC, but the latter effect became nonsignificant after outlier removal. No differences were observed for N2, N3, or REM stage durations (**Supplementary Figure 3B).** Thus, overall sleep macroarchitecture is largely preserved in BP relative to HC, although BP shows greater between-individual variability.

### Increased slow sigma power is a BP-specific NREM signature

We extracted N2 and N3 epochs and compared NREM microarchitecture across BP, SCZ and HC groups. Absolute power in delta frequencies (1-4 Hz) in both N2 and N3 was decreased in BP compared to HC (**Figure 1A, Supplementary Figure 4A**). Fast sigma (13-15 Hz) power was decreased across NREM in central and parietal channels in BP compared to HC (**Figure 1A, E-F; Supplementary Figure 4A)**, paralleling the known SCZ versus HC deficit (**Supplementary Figure 4C**). In contrast, frontal NREM absolute slow sigma (10-13 Hz) power was significantly increased in BP relative to both HC (largest N2 effect at channel FT7, Cohen’s *d* = 0.49, adjusted p = 0.03) and SCZ (largest N2 effect at channel FT7, Cohen’s *d* = 0.69, adjusted p = 0.0005; **Figure 1A-D, Supplementary Figure 4A-B).** The increase in slow sigma power was specific to BP, suggestive of a diagnosis-distinguishing feature in NREM physiology.

**Figure 1:**
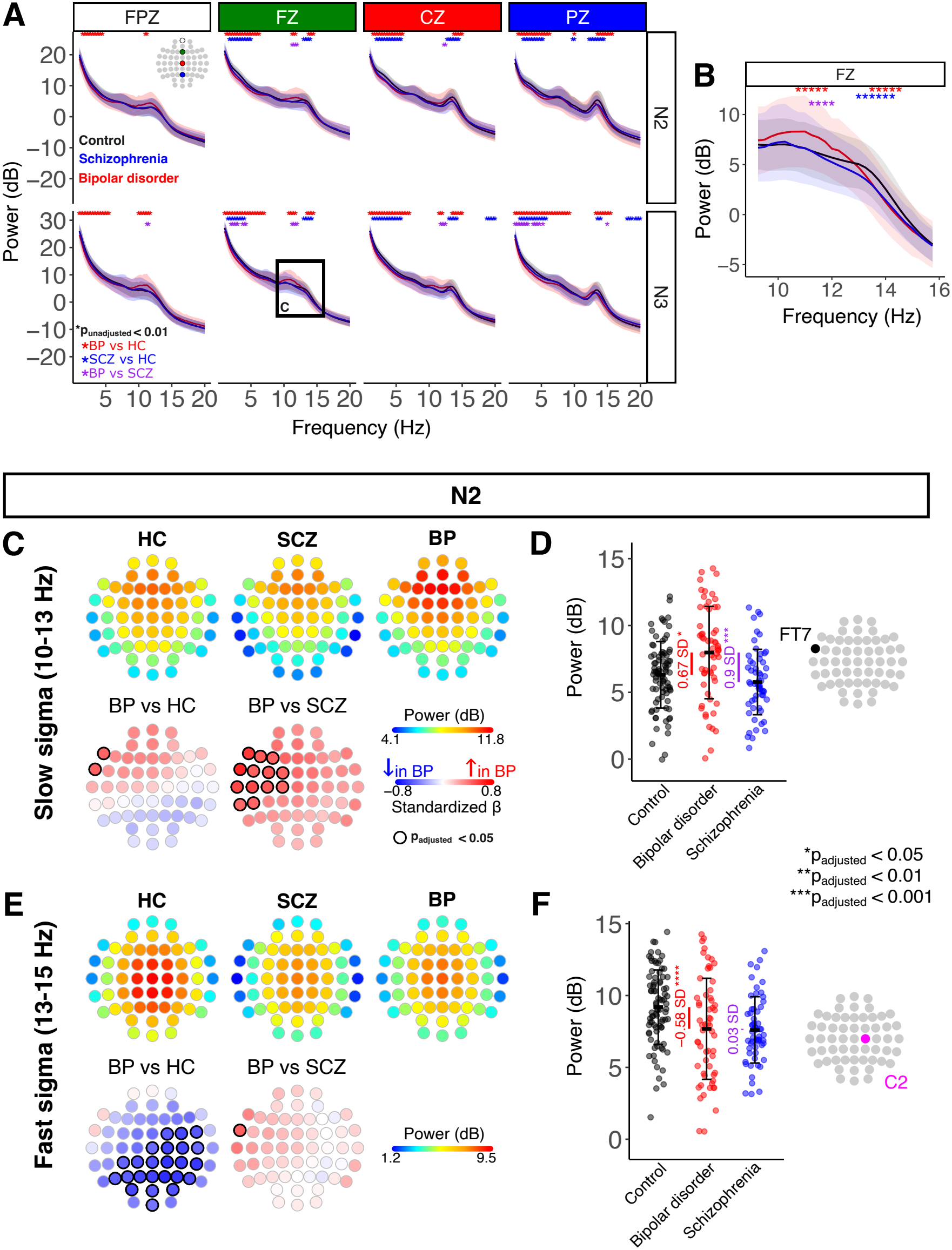
Slow sigma power is increased in BP relative to HC and SCZ. A) Spectral power for 0.5-20 Hz in N2 and N3 epochs in midline channels FPZ, FZ, CZ, and PZ. Traces show group averages for HC (black), SCZ (blue) and BP (red) traces. Shaded areas indicate mean ± 1 SD. Asterisks indicate frequencies with nominal p-value < 0.01 for BP vs HC (red), SCZ vs HC (blue), and BP vs SCZ (purple). B) Inset from A: 9 to 16 Hz power at FZ in N3. Topographic comparisons of C) slow sigma and E) fast sigma power in N2, with average HC, SCZ, and BP slow sigma and fast sigma power shown in the top row. Second rows show comparisons between the denoted disease groups, where bolded electrodes indicate an empirically adjusted p-value < 0.05 for a given channel. Red indicates higher power in BP relative to HC or SCZ, while blue indicates lower power. D) Slow sigma power at FT7 and F) fast sigma power at C2 (right) in HC (black), BP (red), and SCZ (blue).

### Slow (11 Hz) spindles are morphologically altered in BP, with preserved density at the default detection threshold

Because spindle activity falls in the sigma frequency range, we asked whether the BP-specific slow sigma elevation reflected changes in 11 Hz slow spindles. We detected slow sleep spindles in N2 or N3 using a continuous wavelet transform with complex Morlet wavelets centered at 11 Hz, using our previous default detection parameters^12,36^ (core interval ≥0.3 s exceeding 4.5x the mean of the whole-signal wavelet magnitude, flanking interval ≥0.5 s exceeding 2x; **Figure 2A**). Increased spindle density could plausibly explain higher slow sigma power, but at this detection threshold 11 Hz spindle density did not differ between BP and HC or BP and SCZ in either N2 or N3 (**Figure 2B; Supplementary Figure 5**). We therefore examined other spindle measures. There were no differences in peak-to-peak spindle amplitude in BP compared to HC or SCZ. 11 Hz spindles in BP were longer in duration in the frontal electrodes (**Figure 2B; Supplementary Figure 5**), matching the distribution of increased slow sigma power we observed. Full-width-at-half-maximum (FWHM) of 11 Hz spindles was also elevated in BP over a broad area of the scalp compared to HC. Chirp, or intraspindle deceleration, was unchanged in BP compared to HC (**Figure 2B; Supplementary Figure 5**).

**Figure 2:**
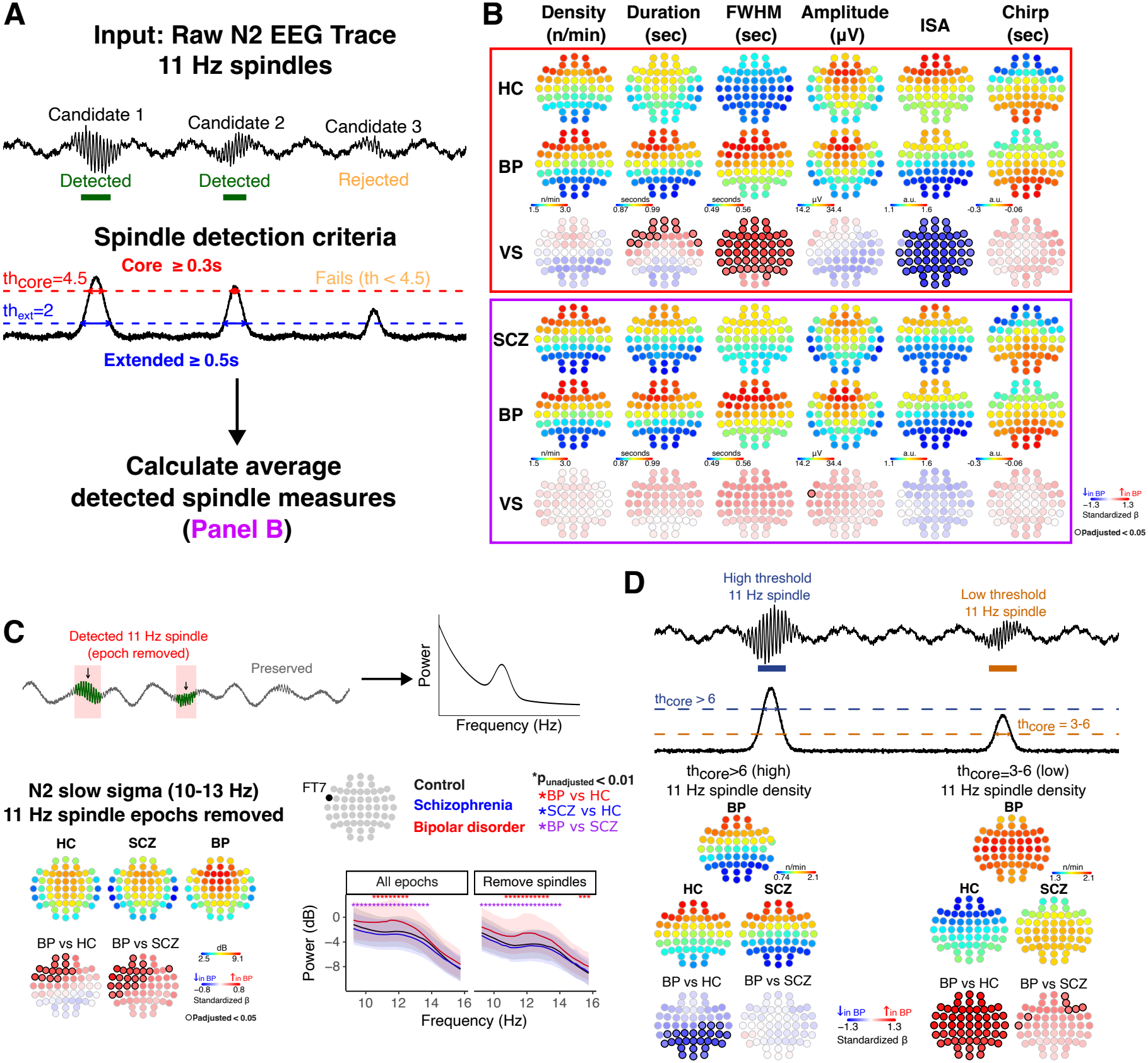
BP-specific increase in slow sigma power reflects an excess of low amplitude N2 11 Hz spindles. A) Schematic of automated spindle detection method, where candidate events are identified when wavelet coefficient magnitude exceeds a threshold relative to the background mean. B) Average N2 11 Hz spindle density, duration, FWHM, amplitude, ISA, and chirp as detected using the parameters in A. BP vs HC (top) and BP vs SCZ (bottom) comparisons are shown for all six spindle measures. C) Effect of removing spindle-containing epochs on slow sigma power. Top: schematic of the spindle-containing epoch removal and spectral analysis pipeline. Bottom left: topoplots of average N2 slow sigma power after 11 Hz spindle-containing epoch removal and group-by-group comparisons. Bottom right: spectral power from 9-16 Hz, comparing N2 power at FT7 with all epochs (left) or 11 Hz spindle-containing epochs removed (right). D) Low- and high-threshold 11 Hz spindle densities. Top: schematic of threshold criteria distinguishing low- and high-threshold spindles. Bottom: topoplots of N2 11 Hz spindle density for each threshold, compared across diagnostic groups.

Longer spindles with increased FWHM and unchanged peak-to-peak amplitude (**Figure 2B)** suggests spindle morphology is altered in BP. We examined this more closely by time-locking each detected spindle to its peak, then averaging across events for one individual and then by group (**Supplementary Figure 6A**). In the peak-locked raw EEG (**Supplementary Figure 6B**) and sigma-bandpassed EEG (**Supplementary Figure 6C**), BP spindles appeared more prolonged than HC spindles, with increased amplitude in the flanking windows, consistent with increased duration of the spindle interval. To quantify where along the spindle waveform the three groups differed, we next derived the amplitude envelope of the sigma-bandpassed signal using the Hilbert transform. The BP 11 Hz spindle envelopes were increased relative to HC and SCZ across the regions flanking the spindle peak (**Supplementary Figure 6D, E**). At ±1 second from the peak of the spindle, BP slow spindle magnitude remained elevated, whereas spindle peak itself did not differentiate the three groups to the same degree (**Supplementary Figure 6E**), reflecting preserved absolute peak amplitude. Even ±3 seconds from the peak of the spindle (i.e., well outside the spindle interval), BP magnitude remained elevated, consistent with an elevated background slow sigma activity. This change was concentrated over frontal and frontotemporal channels in both BP versus HC and SCZ contrasts, across N2 and N3 (**Supplementary Figure 6E**). Of note, contrasts between BP and SCZ were substantially weaker than BP versus HC across all observed 11 Hz spindle measures, though slow sigma activity was elevated in BP versus SCZ. Thus, BP slow spindles detected with our default criteria have preserved peak amplitude but sit on a background of elevated slow sigma activity. This observation may also account for the increased slow sigma power in BP and explain the reduced N2 integrated spindle activity (ISA; **Figure 2B**), which is normalized to that background.

### Elevated slow sigma power in BP is oscillatory activity that persists after removing detected spindles

We next asked what drives the elevation in baseline slow sigma activity in BP, specifically whether it reflects genuine oscillatory activity or a broadband/aperiodic shift, and whether it is separable from the discrete 11 Hz spindles captured by our default detection parameters. We divided recordings into 4-second epochs and decomposed the slow sigma band spectrum, comparing power over all epochs with power derived after removing all spindle-containing epochs. Across NREM, even after spindle removal, increased slow sigma power persisted in BP compared to both HC and SCZ (**Figure 2C; Supplementary Figure 7A**). We hypothesized that this residual activity reflects slow sigma activity that falls below our default spindle detection threshold. To address this possibility, we first confirmed that the residual epochs comprised oscillatory slow sigma activity rather than an aperiodic 1/f shift. We separated periodic from aperiodic spectral components with IRASA (irregular-resampling auto-spectral analysis)^43^. The increased BP peak remained present in the periodic component even after spindle removal without change in the aperiodic component (**Supplementary Figure 7B, C**), establishing this background increase as genuine narrowband slow sigma oscillation that is independent of detected spindles.

Consistent with this, direct sample-level analysis of raw wavelet coefficients at FT7 (the channel with the largest increase in slow sigma power in BP relative to HC) confirmed elevated wavelet activity in the slow sigma range without relying on epoch removal. Mean coefficient power was elevated in BP relative to HC or SCZ within both non-spindle and spindle-containing epochs in both N2 and N3. Notably, SCZ did not differ from HC in any comparison (**Supplementary Figure 7D**). Thus, the “non-spindle”, background slow sigma wavelet coefficient power is oscillatory and elevated in BP, supporting our hypothesis of sub-threshold spindle activity that falls below our default detection threshold.

### Increased density of subthreshold spindle events in BP

Because our spindle detection algorithm normalizes wavelet magnitude to an NREM-wide baseline, elevated background slow sigma could increase the effective detection threshold and obscure differences in spindle density. To address this possibility, we repeated spindle detection across thresholds, contrasting a low core threshold (between 3-6x the mean of the whole-signal wavelet magnitude) against a high core threshold (>6x the mean; **Figure 2D, top**). At the low threshold, BP showed a significant frontal excess of slow spindles relative to HC (largest N2 effect at F2, Cohen’s *d* = 1.22, adjusted p = 1×10^-4^) and SCZ (largest N2 effect at F8, Cohen’s *d =* 0.69, adjusted p = 0.008) in both N2 and N3 (**Figure 2D; Supplementary Figure 8A**). This was not present at the high detection threshold, where there was instead a central-posterior deficit in BP compared to HC in N2 (**Figure 2D**). These subthreshold events had negative chirp (**Supplementary Figure 8B**) and were coupled to the expected SO phase (**Supplementary Figure 8C**), consistent with physiological spindle events rather than artifact. Thus, increased frontal slow sigma power in BP may partly reflect an excess of low-amplitude, low-threshold spindles.

### Fast (15 Hz) spindle density, slow oscillation, spindle-SO coupling, and connectivity changes in BP are shared with SCZ

We next examined how other aspects of sleep microarchitecture, specifically fast spindles, SOs, spindle-SO coupling, and inter-channel connectivity, were altered in BP compared to HC and SCZ. In contrast to the frontally localized, threshold-labile slow spindle findings, 15 Hz spindle density was broadly reduced in BP relative to HC in both N2 and N3 with smaller amplitude spindles noted in N2 (**Supplementary Figure 9**). These results were similar to what we observed in SCZ, and indeed, there was no significant difference in fast spindle measures between BP and SCZ (**Supplementary Figure 9**). However, chirp was more positive (i.e., less deceleration) in BP compared to HC in both N2 and N3, which is different from what we observed in SCZ versus HC; the BP versus SCZ chirp comparison did not reach significance (**Supplementary Figure 9**). Slow oscillation duration was globally increased with shallower negative slope in BP compared to HC in N3 (**Figure 3A**). Frontally, BP exhibited decreased peak-to-peak SO amplitude (**Figure 3A**). There were sparse changes in BP SO density compared to HC (**Figure 3A**). No SO measures differed significantly between BP and SCZ. Compared to HC, BP exhibited decreased coupling angle of 11 Hz spindles to the SO specific to N2, globally decreased spindle/SO overlap in N2 (less pronounced in N3 and confined to frontal areas), and no change in the consistency of spindle/SO coupling phase (**Figure 3B, C**). There were no significant changes observed between BP and SCZ (**Figure 3C**). Finally, we observed increased connectivity as measured by phase slope index (PSI) in BP compared to HC, specifically from 4-7 Hz in both N2 and N3, and 10-12 Hz limited to N2. Again, no significant difference in connectivity was observed between BP and SCZ, the latter of which also previously exhibited hyperconnectivity compared to HC^12^ (**Supplementary Figure 10**).

**Figure 3:**
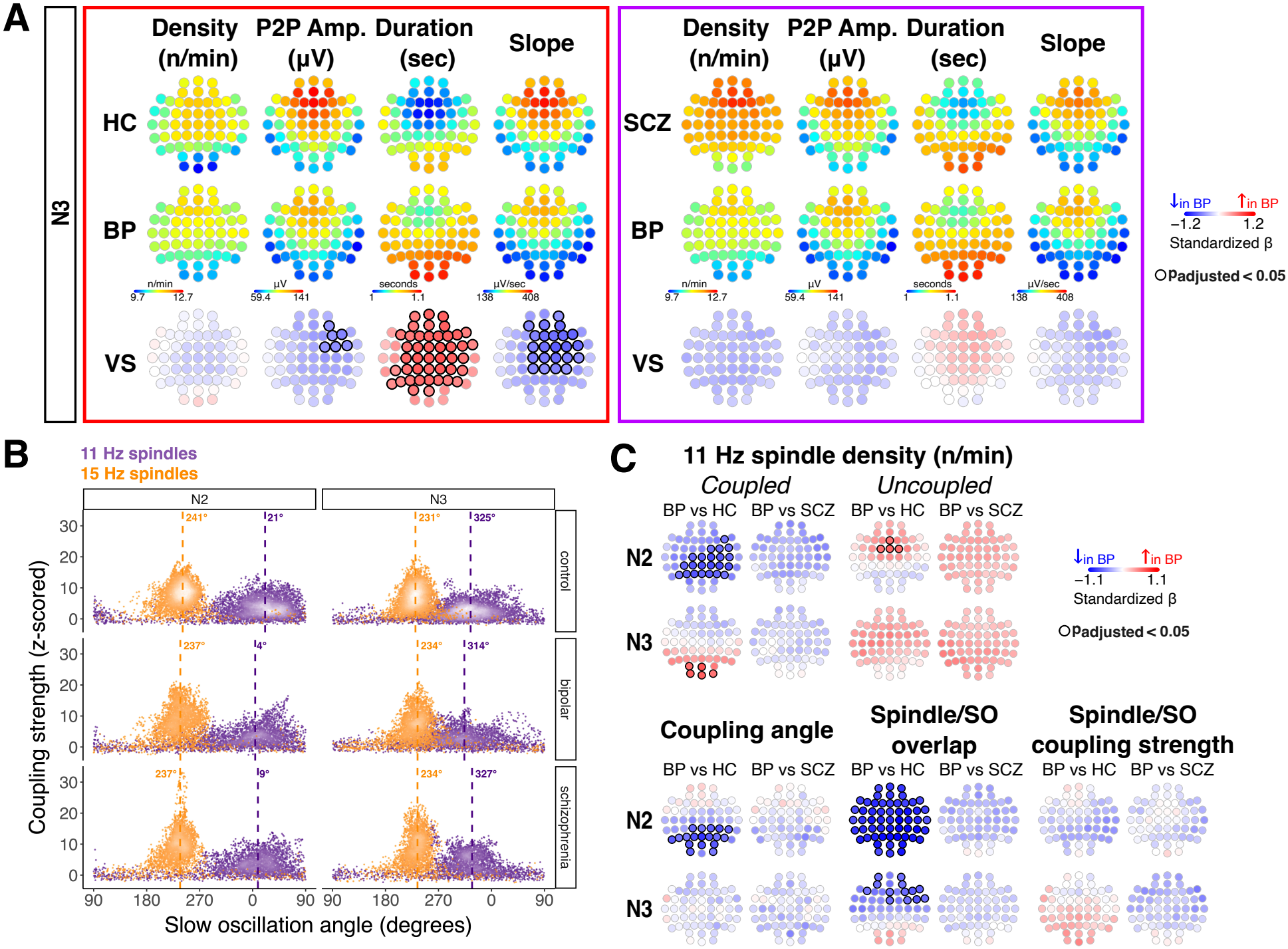
SOs and their coupling with spindles are altered in BP compared to HC but not relative to SCZ. A) Average N3 SO density, peak-to-peak amplitude, duration, and negative slope in HC, SCZ, and BP, and associated group-by-group comparisons. B) Average N2 and N3 SO/spindle coupling angle versus coupling strength in HC, BP, and SCZ. Each point represents one channel from one individual. C) N2 and N3 11 Hz spindle and SO coupling measures, compared between BP vs HC and BP vs SCZ.

### Associations of medication status and clinical symptoms with NREM EEG features in BP

Most BP patients were on at least one medication, with heterogeneous clinical symptomatology in terms of mood and psychotic features. We asked whether these variables correlated with NREM EEG signatures, in particular 11 Hz spindle changes. Comparing BP patients on or off a given medication, we focused on the mood stabilizers lithium and valproic acid (VPA), antipsychotics olanzapine (OLZ) and quetiapine (QTP), and benzodiazepines (BZDs), as these were the medications used by at least a third of patients (see **Supplementary Table 3** for a full list of medications). We observed increased N2 slow sigma power in the CPZ and P1 channels in BP patients on benzodiazepines (**Figure 4A, B**) and attenuated intraspindle deceleration (i.e., increased chirp) in the FC3 channel in BP patients taking lithium (**Figure 4C**). There were no significant differences between BP patients on or off a given medication for N3 slow sigma power or overall NREM fast sigma power. Besides differences in chirp noted above, we did not note any differences grouped by medication in N2 11 Hz spindle density, duration, FWHM, peak-to-peak amplitude, or ISA (**Figure 4C**) or in low threshold 11 Hz spindle density (**Figure 4D**). Thus, we found no consistent relationship between any individual medication and the broader slow spindle changes in BP. However, as nearly all patients were medicated, we cannot exclude medication effects as a contributor to the observed group differences, especially since patients were commonly taking multiple medications.

**Figure 4:**
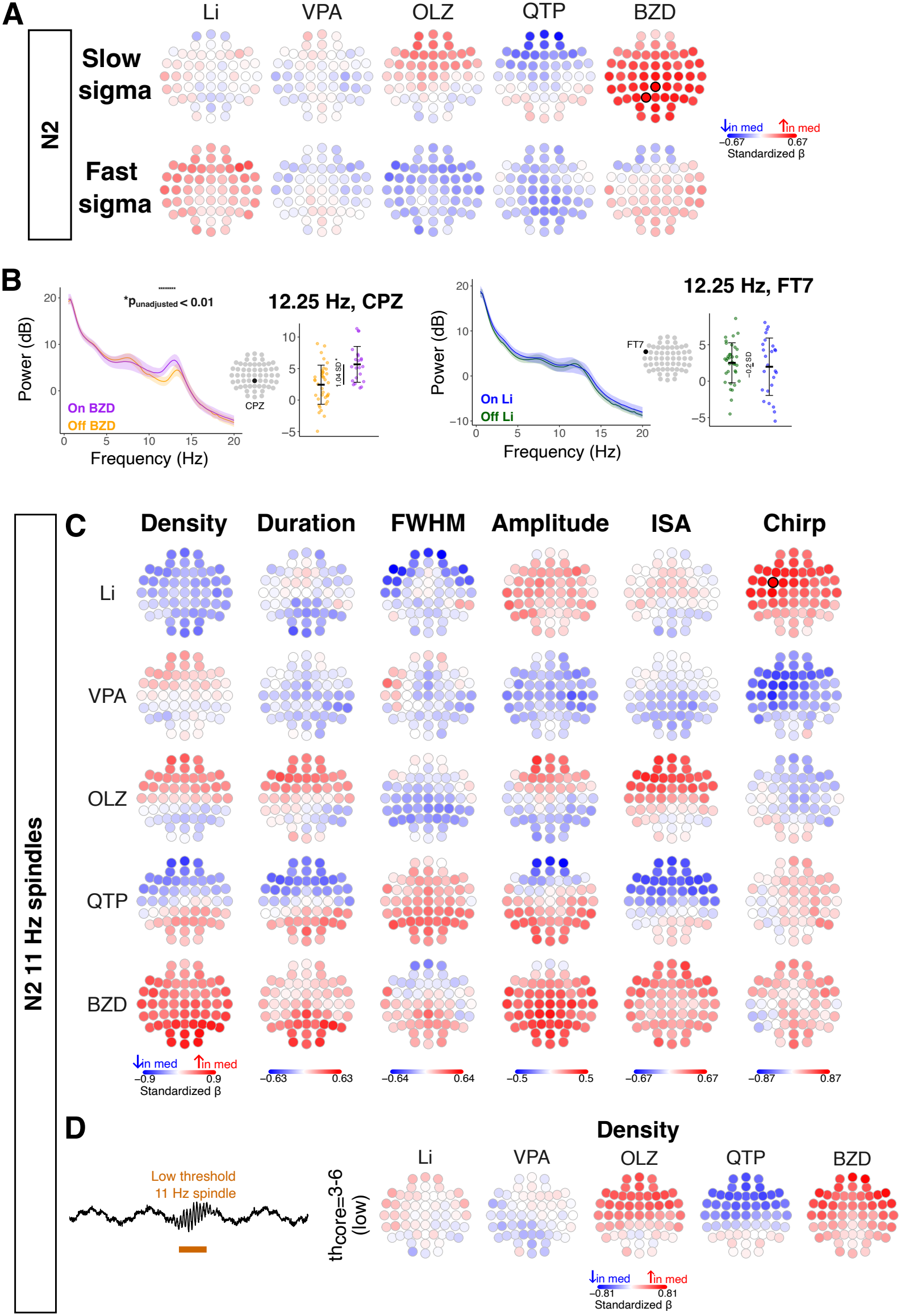
Medication status does not account for the 11 Hz spindle signature in BP. A) Comparison of slow sigma and fast sigma power in N2 between BP patients on vs off each medication. B) Representative spectral power traces (left) and power at 12.25 Hz (right) for BP patients on vs off benzodiazepines (CPZ; top) or lithium (FT7; bottom). C) Comparison of N2 11 Hz spindle density, duration, FWHM, amplitude, ISA, and chirp between BP on vs off medication. D) Comparison of low and high threshold 11 Hz spindle density in N2 and N3 between BP on vs off a given medication. For all panels in this figure, red indicates an increase while blue a decrease in the medicated BP group.

Next, we investigated whether sleep EEG measures in BP were associated with clinical symptom scales. We found higher YMRS scores were associated with greater N2 gamma band power broadly across frontal and central channels (**Supplementary Figure 11A**) as well as greater N2 beta and delta power at Fp1. YMRS was not significantly associated with any slow spindle measures, including low threshold spindle measures (**Supplementary Figure 11A**). HAM-D-17 showed a more limited association, with higher scores linked to lower N3 theta power at two central/frontocentral channels (C2, FC2; **Supplementary Figure 11B**), and no significant spindle associations. Notably, these mood metrics were not related to our primary BP-specific signature, namely changes in slow spindle measures.

In addition to mood symptoms, BP can present with psychotic symptoms, especially during mood episodes. We used the positive and negative syndrome scale (PANSS) to investigate whether psychotic symptomatology based on a five-factor model^12,53^ was related to NREM EEG characteristics in BP. In both N2 and N3, there was a significant positive correlation of disorganized/concrete factor score with beta power in a sparse number of channels (Fp1 in N2, Fp1, FPZ, and AF3 in N3; **Supplementary Figure 12**). Gamma power (Fp1 and FPZ) also showed a positive correlation with the disorganized/concrete factor score in N2. We did not observe significant correlation of any of the PANSS sub-factors with slow or fast sigma power within BP.

### The Akap11 mouse genetic model of BP has increased low threshold spindle density, phenocopying the patient sleep signature

Previous large cohort whole exome sequencing studies implicated loss-of-function mutations in *AKAP11* in BP and SCZ risk^28^. Our previous work showed there was an overall gene dosage-dependent spindle deficit in *Akap11* loss of function mice^40^, consistent with what we and others have observed in patients with SCZ^12,14,33,34,36^. However, prior analysis relied on a single threshold detection for spindle analyses and did not examine how detection parameters influence spindle measures, as we did in patients. We applied the same low and high threshold detection parameters to light-phase NREM epochs recorded from wild-type (WT), *Akap11*^+/-^ (HET), and *Akap11*^-/-^ (KO) mice, with the high threshold matched to the value used in our prior work. Low-threshold spindle density across the 9-15 Hz range was increased in KO mice, while high-threshold spindle density was decreased in a gene dosage-dependent manner, consistent with our previous report^40^ (**Figure 5**). Our findings therefore reconcile the two results as threshold-dependent facets of a single underlying phenotype rather than conflicting observations, and they mirror the low-threshold 11 Hz spindle distinction we identified in BP relative to HC, reinforcing Akap11 mutant mice as a genetically grounded model of human sleep EEG phenotype in BP.

**Figure 5:**
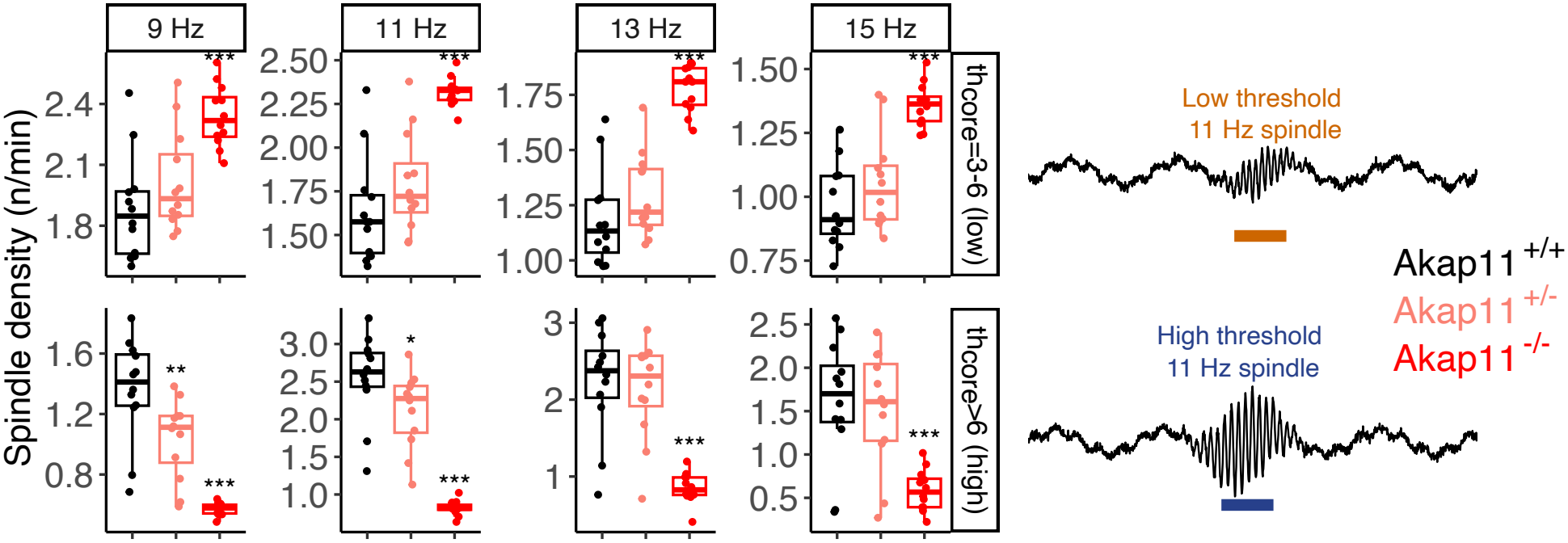
Increased density of low threshold spindles in Akap11^-/-^ mice parallel the BP-specific signature. NREM spindle density in low (top row) and high threshold (bottom row) spindles across a range of central frequencies in male WT, Akap11^+/-^, and Akap11^-/-^ mice in the light cycle. Asterisks denote significance compared to the WT group. P-values adjusted for multiple comparisons. *p < 0.05, **p < 0.01, ***p < 0.001. N=12 male mice per group.

### Slow spindle measures distinguish BP from HC via feature-based classification, but show limited discrimination between BP and SCZ

Previously, we demonstrated predictive models trained on NREM EEG measures, in particular fast spindle measures, could distinguish SCZ from HC in independent cohorts^12^. BP and SCZ have substantial phenotypic, genetic, and symptomatology overlap that makes it difficult to separate the two in clinical practice. We set out to determine whether sleep EEG can be leveraged to achieve diagnostic separation between BP and SCZ, utilizing features across N2 and N3 (see **Methods** for a description of features) that differed between the two groups.

As a proof of principle, we first asked whether NREM features could separate BP from HC, where more features differed between groups. We trained on the 60 GRINS2.0 BP patients and 85 mixed-cohort HC that were part of our primary analyses, building three classifiers: 1) all significant features, 2) restricted to 11 Hz spindle measures, and 3) restricted to 15 Hz spindle measures. Models were trained as detailed in the **Methods** and in **Figure 6A**. We applied each model to a held-out dataset: 37 BP patients, and 85 HC from both GRINS1.0 and GRINS2.0 (**Table 1B**). All three models separated BP from HC in the held-out test set, with best performance in the slow spindle model (AUC = 0.90), exceeding both the full feature model (AUC = 0.82) and the fast spindle model (AUC = 0.70; **Supplementary Figure 13B**). Slow spindle measures alone can therefore distinguish BP from HC, and fast spindle measures that discriminate SCZ from HC^12^ are comparatively less informative for BP.

**Figure 6:**
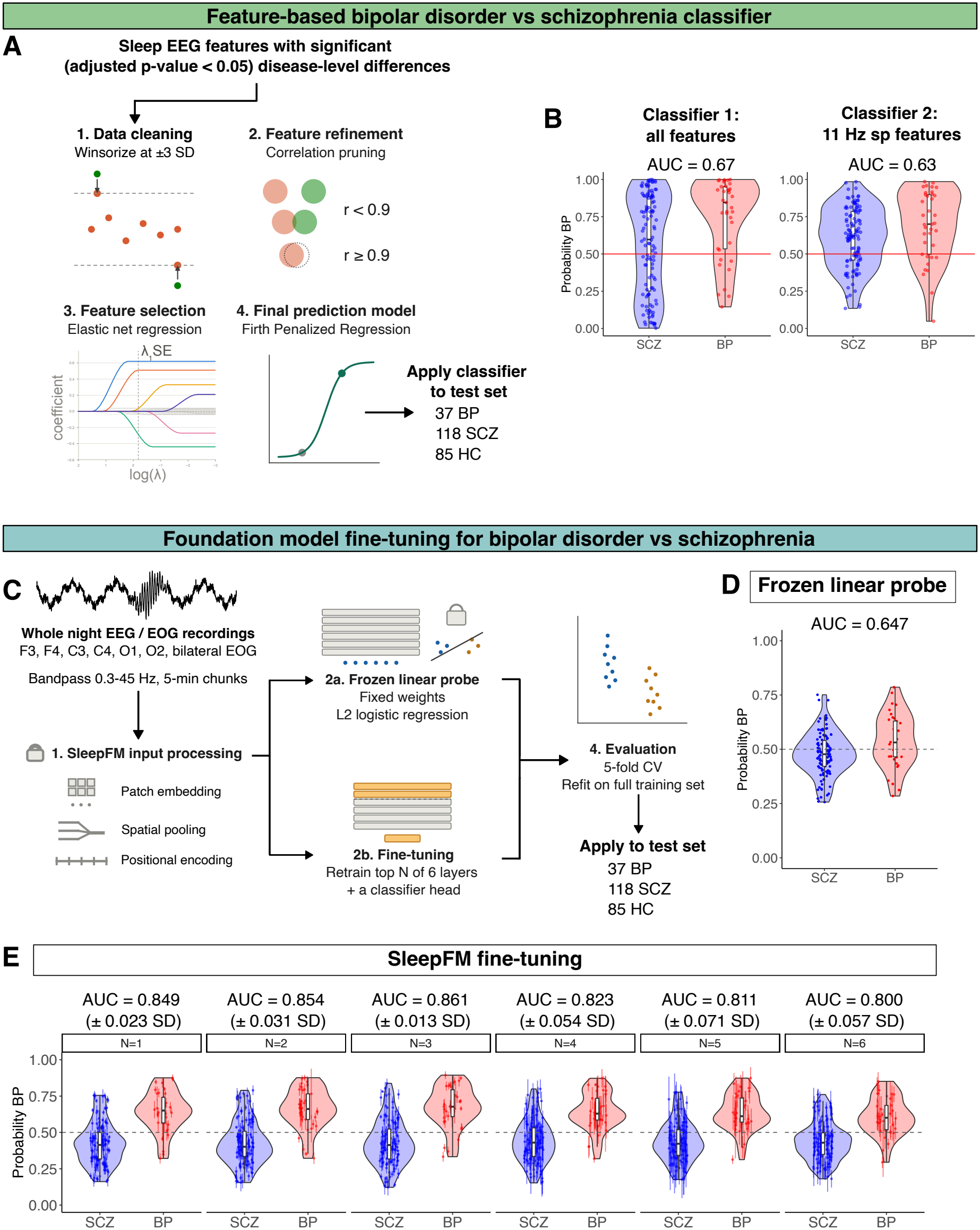
Feature-based classifier underperforms SleepFM fine-tuning, which diagnostically separates BP from SCZ. A) Feature-based classifier workflow. B) Predicted P(bipolar disorder) on held-out SCZ and BP patients, from classifiers trained on the primary BP and SCZ analysis set using all disease-significant features (left) or 11 Hz spindle features only (right). C) Workflow for SleepFM frozen linear probe and fine-tuning approaches. D) Performance of the frozen backbone linear probe, trained on the primary BP and SCZ analysis set, applied to the held-out BP and SCZ test set. E) Performance after progressive fine-tuning of SleepFM’s six transformer layers, applied to the held-out SCZ and BP test set. For each fine-tuning depth, the models were re-initialized with 5 random seeds. Each point reflects the mean prediction across seeds, with error bars depicting SD. AUC values in E are averaged across seeds, with SD reported.

We then applied the same pipeline to our BP versus SCZ contrast. Of the 136 features differing between BP and SCZ at an empirically adjusted p < 0.05, 129 survived the cohort quality filter (described in **Methods**; **Supplementary Figure 13A**). As above, we tested all cohort-cleaned features and slow spindle features alone. Only one fast spindle feature differed between BP and SCZ; as such, we did not include a fast spindle feature set in the BP versus SCZ comparison. Applied to the held-out test set of 37 BP from GRINS2.0 and 118 SCZ patients from GRINS1.0, both the all-feature classifier and slow spindle feature-only classifier showed limited discrimination (AUC = 0.67 and 0.63, respectively) (**Figure 6B**). Predicted disease probabilities did not differ significantly between GRINS1.0 versus 2.0 HC, indicating no cohort-related shift in classifier scores (**Supplementary Figure 13D**).

The inability of our BP versus SCZ classifier to achieve meaningful diagnostic separation may reflect the known similarities between the two disorders. We applied our BP versus HC classifiers to held-out SCZ cases, testing whether SCZ would score more BP-like. Rather than resolving toward either BP or HC, predicted probabilities for SCZ were broadly distributed across the decision boundary for all models (**Supplementary Figure 13C**). Interestingly, especially for the fast and slow spindle feature models, there were a cluster of SCZ individuals that scored highly in probability of BP (**Supplementary Figure 13C**), which plausibly reflects the known substantial heterogeneity of phenotypes within SCZ. Together, these results indicate that slow spindle changes are a robust marker of BP relative to HC. This signature does not generalize to distinguishing BP from SCZ or to characterizing SCZ itself, pointing to a genuine but subtler EEG distinction between the two disorders rather than an absence of one.

### Fine-tuning SleepFM separates BP from SCZ

The analyses above were restricted to N2/N3 microarchitecture summarized across the night. We next asked whether the whole-night recording, without restriction to sleep stage or predefined features, contains information that separates BP from SCZ. Foundation models are pretrained on very large, heterogeneous datasets to first learn general-purpose representations, and can subsequently be fine-tuned on a much smaller, task-specific sample. To maximize signal extraction with our relatively small dataset, we leveraged SleepFM, a foundation model pretrained on over 585,000 hours of overnight polysomnography from more than 65,000 participants^41^ (**Figure 6C**). SleepFM takes 5-minute EEG segments as input, generating embeddings (i.e., EEG signal summaries) for each whole-night recording (see **Methods** for more details). We first asked whether these embeddings were sufficient to distinguish BP from SCZ without any supervised training, by performing frozen zero-shot embedding analyses and comparing distances between individuals’ embeddings and by unsupervised clustering. BP and SCZ embeddings were marginally further apart from each other than from members of their own group (inter-group mean Euclidean distance 2.97 versus 2.78 within SCZ and 3.04 within BP, mean-centered cosine similarity -0.02 between groups versus 0.01-0.02 within, permutation p = 0.002 for both metrics; **Supplementary Table 4A, B; Supplementary Figure 14A, B**). Thus, between-group distance was only about 2% larger than the average within-group distance. K-means clustering (k = 2) of the embeddings produced clusters that were mixtures of both diagnoses (adjusted Rand index = 0.06; **Supplementary Figure 14C**). In sum, although frozen SleepFM embeddings exhibited small but statistically significant differences in pairwise distances and similarities between diagnostic groups, unsupervised clustering showed limited agreement with diagnosis, prompting us to explore supervised learning approaches.

We first applied supervised transfer learning on top of SleepFM, beginning with linear probing of frozen embeddings. We trained a linear classifier on subject-level embeddings to estimate the probability of an individual having BP. A linear probe of our BP and SCZ primary analysis set trained this way on the frozen SleepFM backbone showed limited discrimination (5-fold cross-validated AUC = 0.70, held-out AUC = 0.65; **Figure 6D**). Reassuringly, we did not observe cohort bias in the frozen backbone probe (AUC = 0.50 for HC comparisons; **Supplementary Figure 15A**). We next updated the representation itself by progressively fine-tuning the six transformer layers of the model directly. Fine-tuning any transformer layer improved diagnostic performance over the frozen baseline, with held-out AUC ranging from 0.80 to 0.86 across unfreeze depths (**Figure 6E**). Repeated five-seed analysis showed performance was strongest and most stable when fine-tuning the final 1-3 layers (i.e., those closest to the output; held-out AUC 0.85-0.86) with modest decline and greater variability across seeds when unfreezing deeper layers (**Figure 6E)**. Cohort bias among HCs remained at chance level across every seed-by-depth combination tested (AUC 0.46-0.49; **Supplementary Figure 15B**), indicating that the improved diagnostic discrimination was not driven by cohort batch effects. Because held-out SCZ subjects were older than held-out BP subjects (**Table 1B**; 36.3 vs 29.7 years, respectively), we repeated held-out evaluation in an age- and sex-matched subset (**Table 1C)**. For both linear probing and fine-tuned models, AUC was preserved (linear probe AUC = 0.68; fine-tuned AUC 0.82-0.90 across unfreeze depths; **Supplementary Figure 15C, D**), indicating BP vs SCZ discrimination was not driven by age or sex differences between groups. Thus, targeted fine-tuning of SleepFM, but not linear probing of its frozen embeddings, separated BP from SCZ in held-out data at this sample size.

To probe which EEG features the fine-tuned model relies on, we correlated per-window diagnostic prediction scores from the three-layer fine-tuned SleepFM model with classical frequency band power derived for the same 5-minute windows. While within-person correlations were weak across all bands, sigma-range power showed the most consistent and strongest associations with prediction scores in both BP and SCZ held-out groups (**Supplementary Figure 16**). Sigma power alone therefore does not account for the fine-tuned model’s predictions. Instead, the pretrained representation may capture the temporal organization of sigma-range and related activity across the whole night, which night-level summary features average away. Together, these results suggest that sleep EEG carries diagnostic information beyond band power and night-level summary measures, and a foundation model can extract it at modest sample sizes.

## Discussion

Here, we extended our overnight hdEEG analyses to identify sleep signatures of BP. Our primary finding is a slow spindle signature in BP characterized by an excess of low-amplitude slow spindle events sitting on a background of elevated narrowband slow sigma oscillatory activity that is recapitulated in a mouse model of BP and SCZ genetic risk. A feature-based classifier built on this signature separated BP from HC but only weakly separated BP from SCZ, whereas fine-tuning an existing sleep EEG foundation model improved discrimination between the two disorders. Together these results identify a candidate biomarker with a genetically grounded model system for mechanistic dissection of circuits underlying BP and suggest that pretrained foundation models can extract diagnostically relevant sleep physiology from relatively smaller clinical samples.

Only a handful of studies have compared spindles between BP and HC, all with fewer than 25 patients per group and with contradictory findings across different spindle detection parameters and clinical features^11,25,26^. The most prominent divergence across studies is where the slow/fast spindle frequency boundary is defined. For example, Ritter et al. compared 24 euthymic BP patients with 25 HC using visual inspection to identify spindles, subsequently subdividing them into slow and fast spindles by frequency (10-13 Hz and 13-16 Hz, respectively), and demonstrated reduced N2 fast spindle density in BP^25^. In contrast, another study leveraged an automated detection algorithm to identify fast spindles as events between 14-16 Hz and found no change in density of fast spindles in patients with history of manic symptoms compared to HC^26^. The spindle detection bands across studies diverge further, with at least one study in euthymic BP versus HC detecting spindles over 12-16 Hz^11^, and slow spindle definitions differ from study to study. Spatial sampling further compounds this: we found our BP-specific slow spindle signature is concentrated to the frontal-most electrodes of a hdEEG setup, whereas the aforementioned studies largely utilized standard PSGs, with frontal-most channels being F3 and F4^25,26^. Finally, amplitude criteria also differ across studies and determine which events are counted as spindles. When thresholds are defined relative to background activity, any group difference in background sigma activity, as we observed in BP, would shift the effective detection threshold. Indeed, a fully automated reanalysis of Ritter et al.’s dataset reproduced the direction of the original finding with quantitatively different estimates, and revealed slightly increased slow spindle density in frontal channels in BP compared to HC^37^. Motivated by our detection parameter-specific spindle findings in patients, reanalysis of our own prior *Akap11* mutant mice data^40^ revealed an increase in the density of low threshold spindles. Thus, automated spindle detection lacks a unifying standard, which may explain apparent contradictory findings across studies with diverse spindle detection methodologies. A single fixed threshold can conceal a real effect as our results show. We recommend that spindle studies report findings across a range of thresholds and frequency definitions as standard practice in the field.

Our core slow spindle finding is not without precedent: in addition to the reanalyzed study results above, one population-based study compared diagnoses across the psychosis spectrum and reported overall slow spindle densities were significantly increased in patients with a history of mania, proposing manic history rather than psychosis as the key variable^26^. Our results are consistent with that dissociation. However, we did not find an association between manic symptomatology and 11 Hz spindle measures within our BP sample. Higher YMRS scores tracked with increased frontal and central gamma power, but there was no consistent relationship with slow spindle density or morphology. HAM-D-17 scores were associated with reduced N3 theta power, but did not have any significant spindle associations. Together with prior studies linking slow spindle density to lifetime mania history rather than current mood state^26^, our findings suggest BP slow spindle changes are consistent disease-related markers. However, formally testing this hypothesis would require longitudinal, repeated measures within individuals across affective and psychotic states.

Medication status was not significantly correlated with the BP slow spindle signature. However, nearly all BP patients were taking at least one medication, and many were taking several. As such, we could only compare different patterns of medication exposure within BP, rather than a true comparison of medicated versus non-medicated patients. Within this framework, we observed isolated effects, namely increased centroparietal N2 slow sigma power with benzodiazepines and attenuated chirp with lithium, but no difference in 11 Hz spindle density, duration, FWHM, amplitude, or ISA at the default or low detection thresholds. The absence of within-BP medication associations does not exclude medication contributions to the BP spindle signature, however. Our sample was small and underpowered to detect modest effects, and polypharmacy limits our ability to separate the effects of individual agents. Therefore, we cannot conclusively attribute the slow spindle signature to disease rather than treatment based on these data alone. *Akap11* loss-of-function mice, which are medication-naïve, show a similar low-threshold spindle excess, supporting a disease-related origin of the BP spindle signature. Definitively answering this question would require medication-naïve or minimally treated patients, unaffected relatives, or longitudinal designs that track and capture medication changes. Likewise, determining whether the slow spindle signature is a stable trait or varies with mood or psychotic state will require repeated within-subject measurement across episodes.

*AKAP11* was first implicated by exome sequencing as a BP risk gene, reaching exome-wide significance when BP and SCZ data were combined^28^; a larger BP exome study has since reported a strong association of *AKAP11* with BP alone^39^. In SCZ alone, *AKAP11* was significant at a 5% false discovery rate but did not reach exome-wide significance in the first nor second analyses of the Schizophrenia Exome Sequencing Meta-Analysis (SCHEMA)^38,54^, reaching exome-wide significance only when SCHEMA data were meta-analyzed with a Psychiatric Genomics Consortium cohort^55^. The *Akap11* mutant mouse is therefore a model of genetic liability shared across the two disorders, and may have stronger evidence as a BP risk gene. Consistent with this, *Akap11* knockout mice showed the same low- versus high-threshold spindle dissociation we observed in BP patients, and our previous work showed reduced spindle density at default thresholds^40^, mirroring findings in SCZ. Shared genetic risk may produce a multidimensional spindle phenotype, with diagnosis reflecting where an individual falls along this spectrum. Two of our findings fit this view. First, the low threshold spindle excess between BP vs SCZ is less than BP vs control (**Figure 2D; Supplementary Figure 8A**). Second, when spindle feature-based classifiers trained to discriminate BP vs HC were applied to SCZ, predicted disease probabilities were broadly distributed. A subset of patients with SCZ received high BP probabilities, consistent with heterogeneity within SCZ and phenotypic overlap with BP (**Supplementary Figure 13C**). Cross-species comparison also has limitations. Humans exhibit a slow-frontal versus fast-centroparietal spindle dichotomy that is not evident in mice^56^, and the BP spindle phenotype was specific to 11 Hz spindles, whereas the analogous findings in *Akap11* mutant mice extended across 9-15 Hz. These differences limit direct translation and suggest other measures altered in *Akap11* mutant mice may reflect the BP-SCZ overlap.

Spindles arise from reciprocal thalamic reticular nucleus (TRN)-thalamocortical interactions, with burst capacity conferred largely by low-threshold Ca^2+^ channels on TRN dendrites^57,58^. A TRN-related circuit-level mechanism could therefore underlie the BP-specific spindle biomarker. Thalamocortical dysfunction is a mechanistic explanation for SCZ-related spindle deficits based on the TRN’s role as a spindle generator in animal models and on convergent thalamocortical findings in patients^12,16,34,36,59–62^. The precedent for gene-to-circuit inference in this domain is established: a patient-derived coding variant in *CACNA1I,* encoding the CaV3.3 channel that paces TRN bursting, produces spindle deficits in mice and links a SCZ risk gene to the same circuit^60^. Direct recording from TRN in *Akap11* mutant animals, paired with cortical EEG, is the natural next step to test whether altered TRN burst firing accounts for low-threshold spindle excess. A genetically linked mouse model also allows us to test whether mood-stabilizing treatment normalizes this slow spindle feature and by what mechanism, which cannot be answered in a cross-sectional patient sample.

We used feature-based classification and foundation model transfer learning to classify diagnostic groups from sleep EEG. The interpretable feature-based elastic net model separated BP from HC well and converged on slow spindle measures, supporting the idea that this signature carries information at the individual-level rather than only in group-level contrast. The same pipeline achieved limited discrimination between BP and SCZ in the held-out test set (AUC 0.63-0.67), while fine-tuning SleepFM on whole-night recordings from the same participants improved discrimination (AUC 0.80-0.86). Notably, these two methods differ in both sleep stages (N2/N3 only versus the whole night) and channels (64-channel hdEEG regions versus six EEG and two EOG channels), and should not be viewed as a direct comparison of methods. Correlating SleepFM-based diagnostic scores with classical band power showed that among the classical frequency bands, sigma-range activity correlated most strongly with the fine-tuned model’s output in both BP and SCZ, although associations were small and should be interpreted cautiously. What our fine-tuned foundation model is using to distinguish BP and SCZ remains an open question, and this is arguably the most pertinent next step towards understanding physiologically and mechanistically what distinguishes BP from SCZ. Translating subtle electrophysiological distinctions into a validated sleep biomarker would offer a concrete tool to reduce diagnostic delays and streamline treatment selection in the clinic and represent a major step toward precision psychiatry.

## Data and code availability

Data and custom code used for analysis in this manuscript will be made available upon publication, or earlier upon reasonable request to the corresponding authors.

## Acknowledgements

The GRINS study is funded by the Stanley Center for Psychiatric Research at the Broad Institute of MIT and Harvard and the Wuxi Mental Health Center. This work was additionally supported by Wuxi Science and Technology Bureau (Y20242114) to JW.

