## Supplementary Figures and Tables for "Convergent sleep spindle signatures in bipolar disorder and *Akap11* mutant mice"

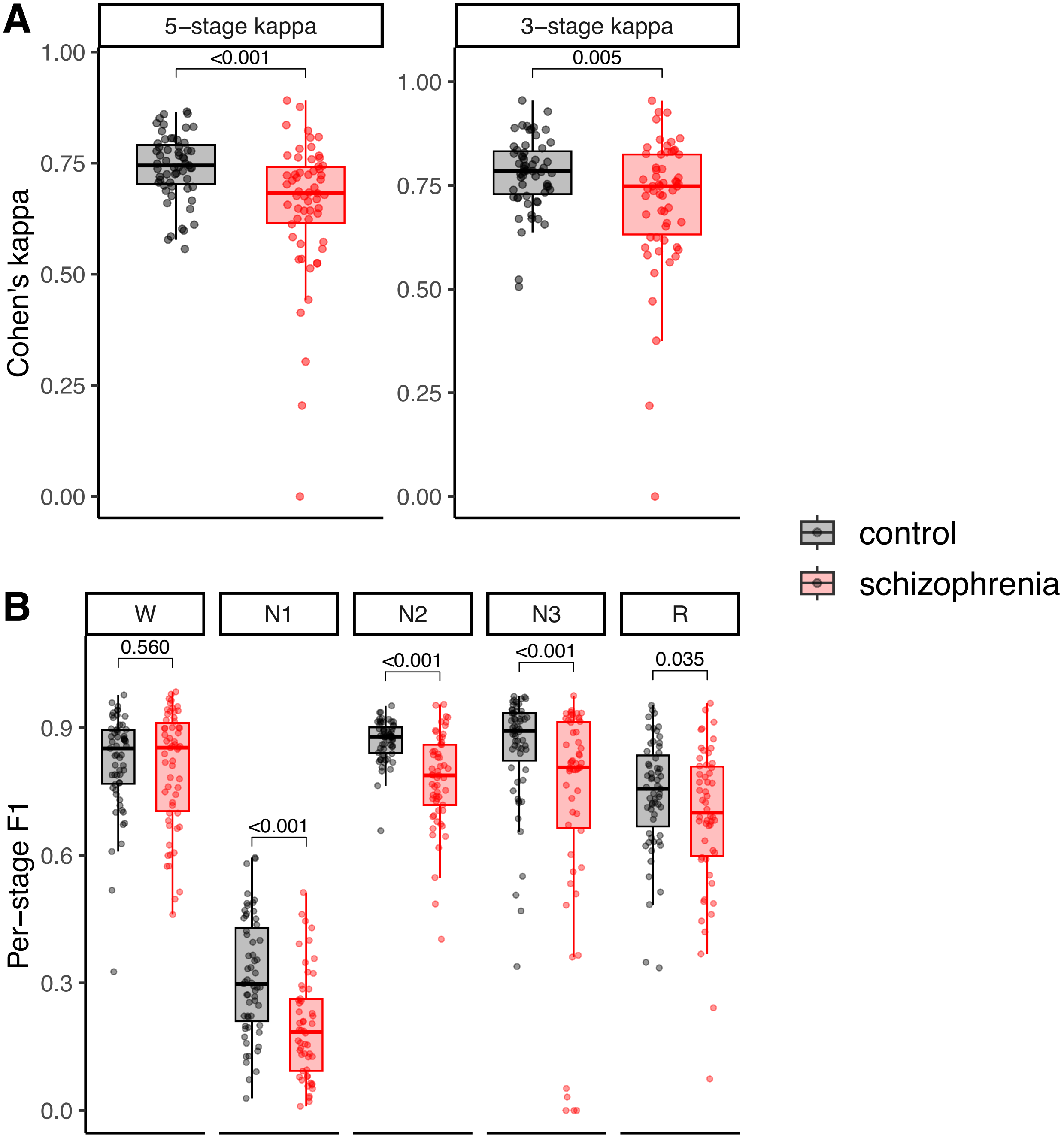


**Supplementary Figure 1: POPS performance in GRINS1.0 HC and SCZ individuals.** A) Cohen's kappa between automated POPS staging and manual staging for HC (black) and SCZ (red) in our primary analysis set. B) Stage-by-stage F1 scores in HC (black) and SCZ (red) in our primary analysis set. For both A and B, values above brackets indicate p-values from HC vs SCZ comparison, adjusted for age and sex.

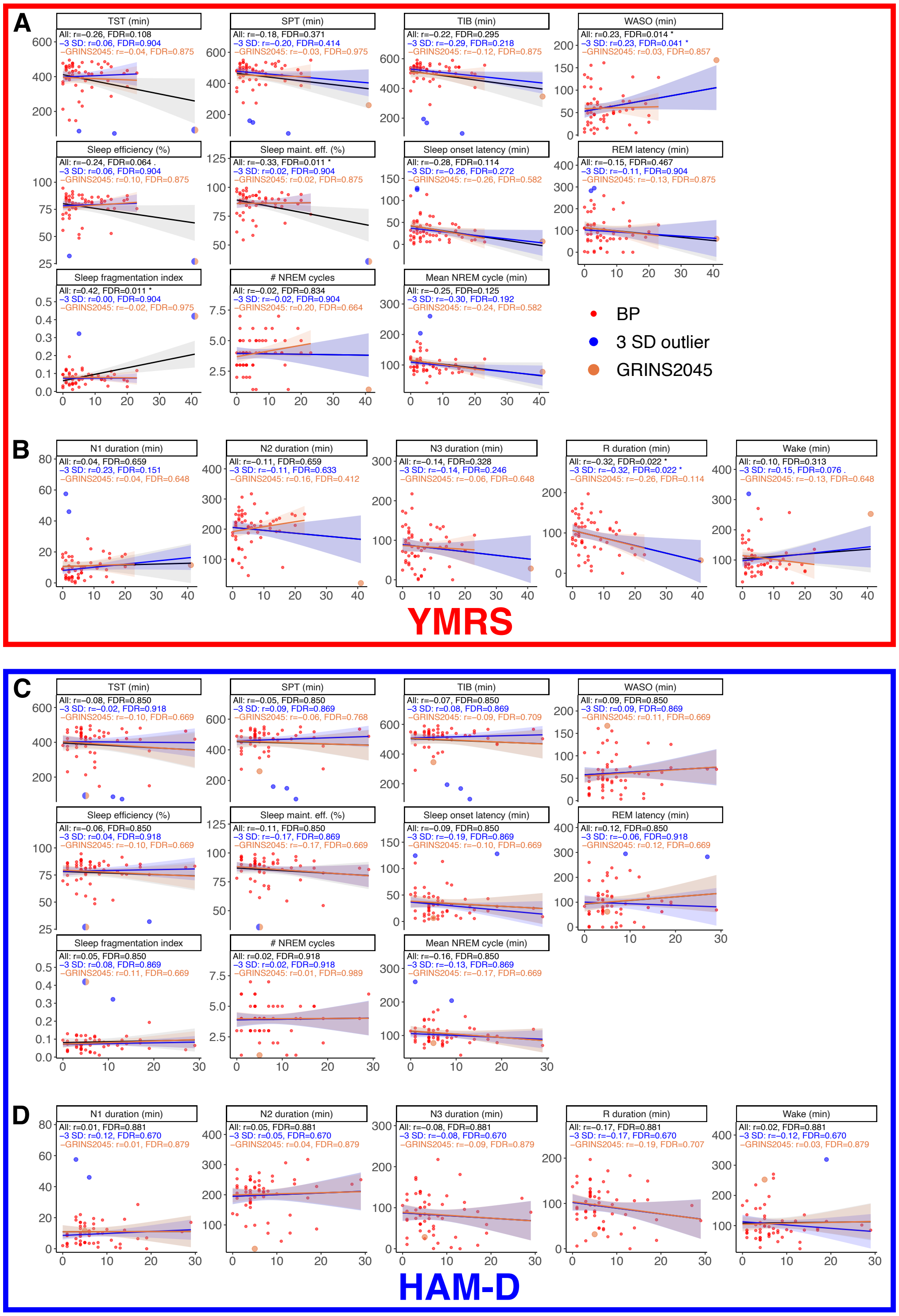


**Supplementary Figure 2: Correlation between sleep macroarchitecture and stage duration measures with YMRS and HAM-D-17.** Correlation of YMRS with A) sleep macroarchitecture measures and B) sleep stage duration measures. Correlation of HAM-D-17 scores with C) sleep macroarchitecture measures and D) sleep stage measures. Black text in each plot denotes statistics computed by including all subjects; blue text denotes removing any outliers more than 3 SD from the mean; orange text denotes removing GRINS2045. Pearson's correlation coefficient r and FDR-adjusted p-values are shown for all plots.

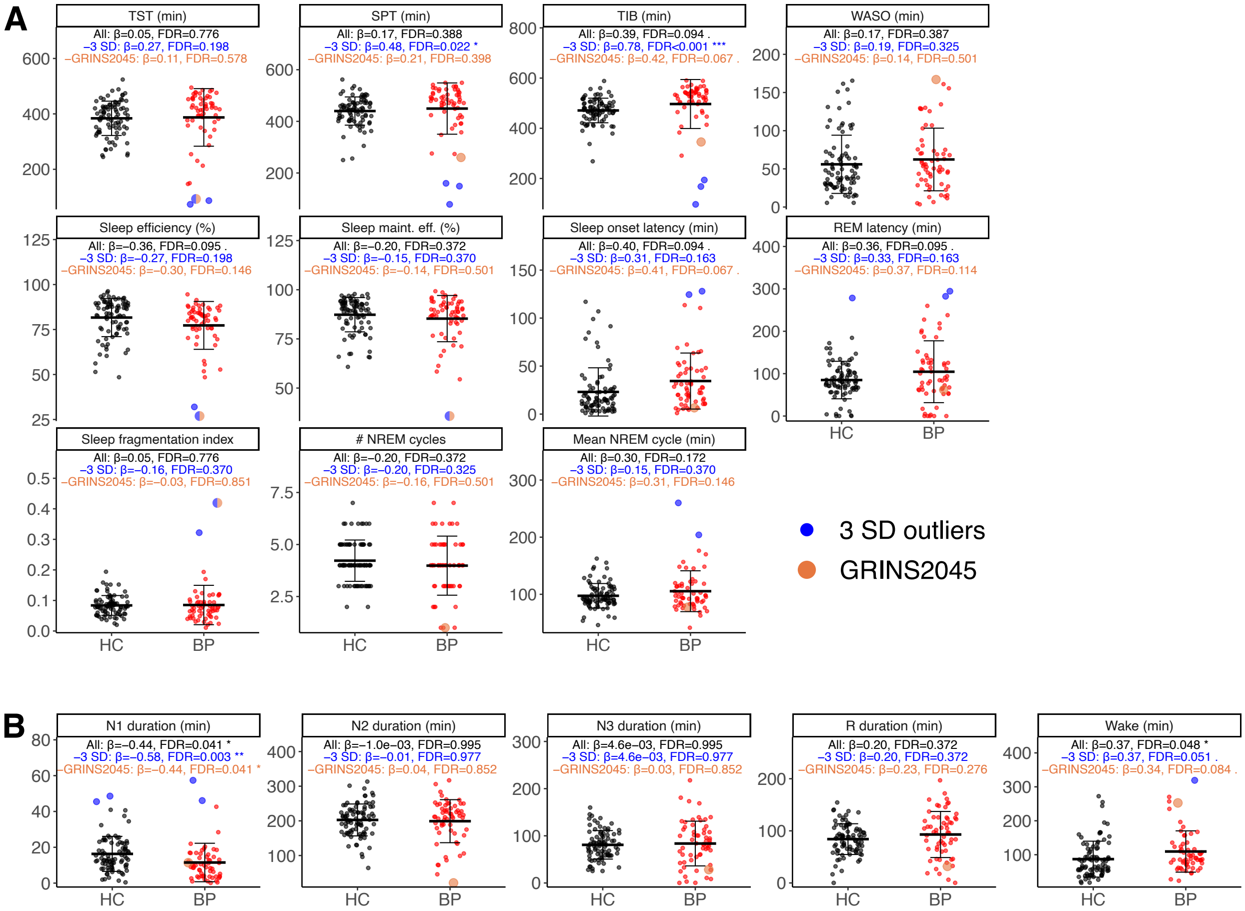


**Supplementary Figure 3: BP versus HC macroarchitecture measures and stage duration measures.** HC (black) and BP (red) A) macroarchitecture measure and B) sleep stage duration comparisons. Black text in each plot denotes statistics computed by including all subjects; blue text denotes removing any outliers more than 3 SD from the mean; orange text denotes removing GRINS2045. Standardized beta values (Cohen's *d*) and FDR-adjusted p-values are shown for all plots.

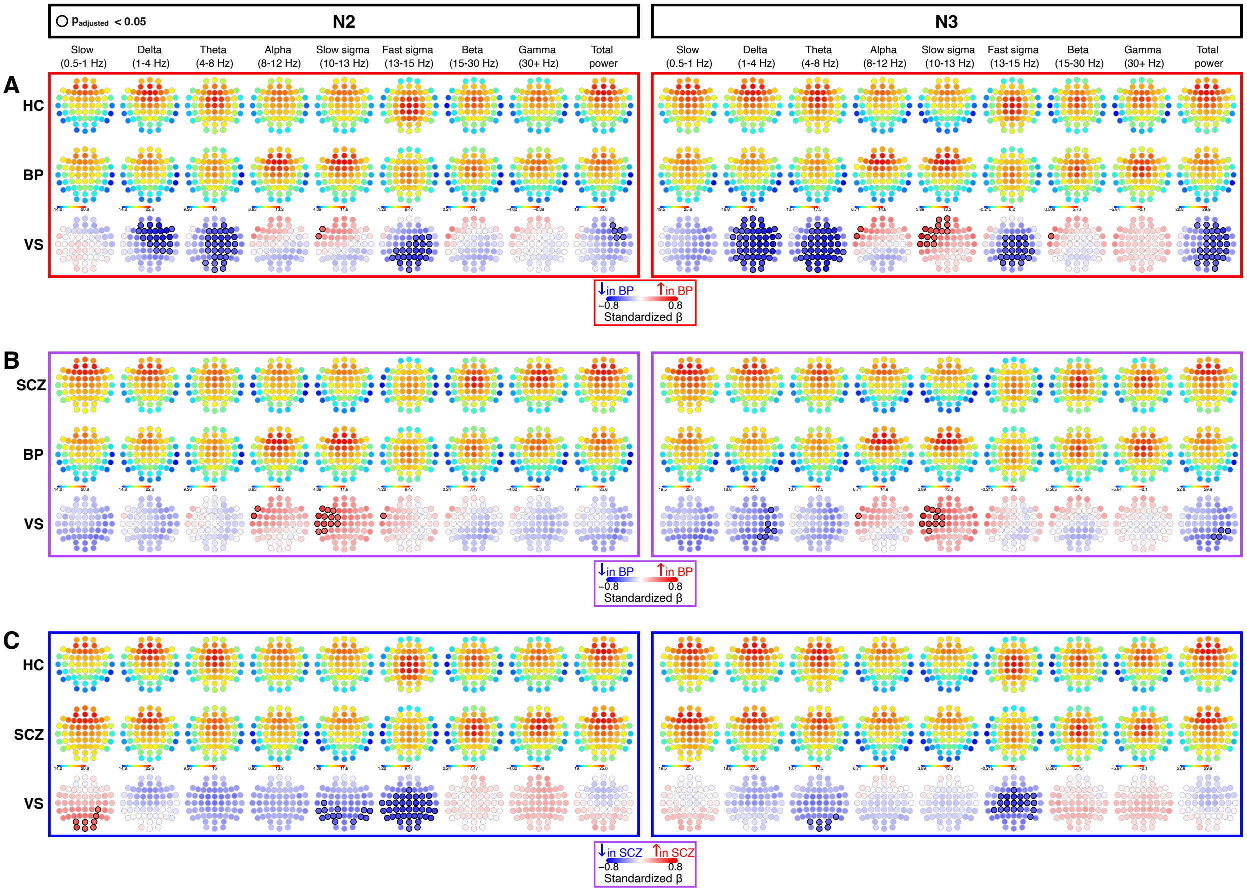


**Supplementary Figure 4: Topographic comparisons of N2 and N3 band power across HC, BP, and SCZ.** Band power comparisons between A) HC vs BP, B) SCZ vs BP, and C) HC vs SCZ.

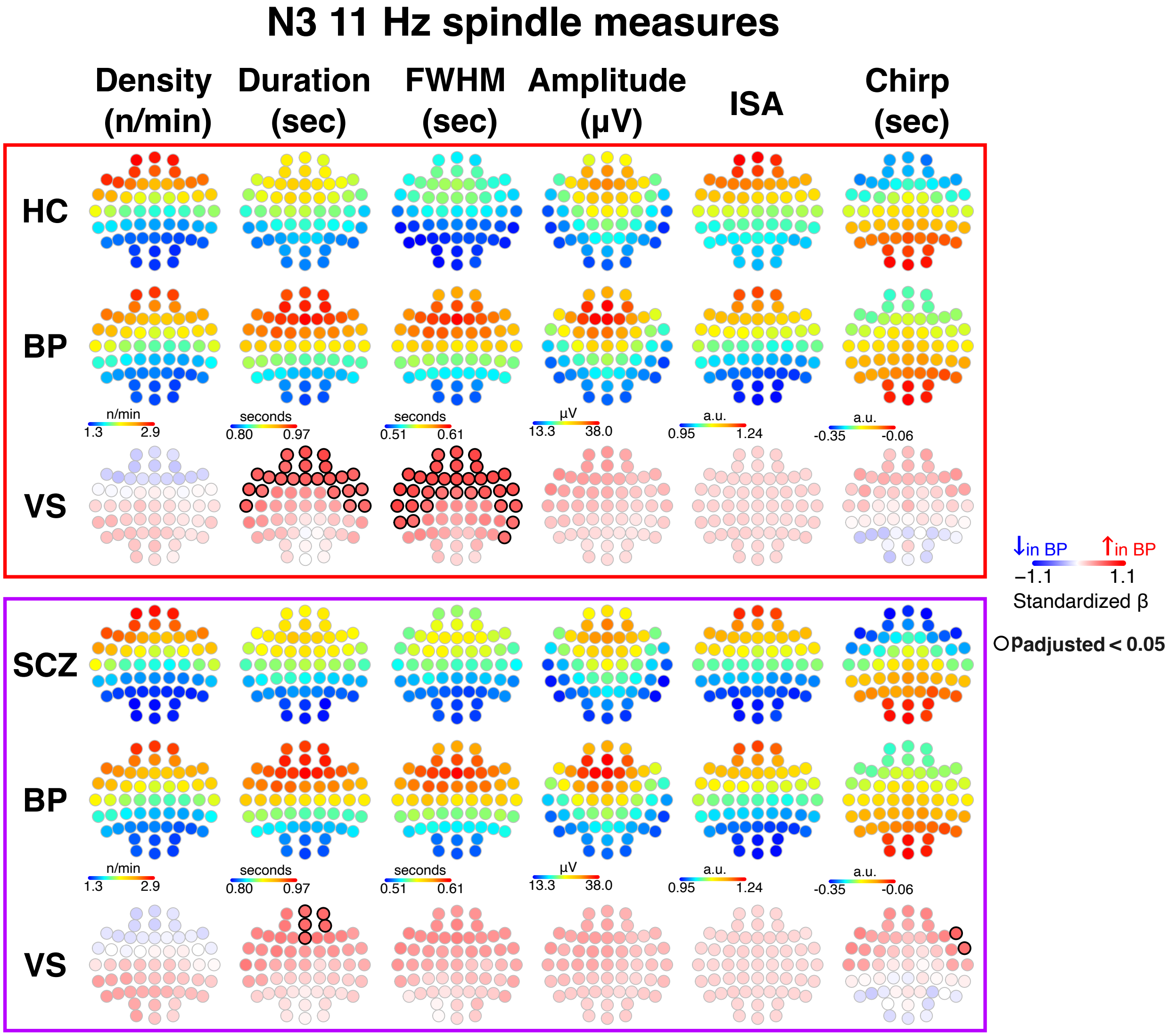


**Supplementary Figure 5: N3 11 Hz spindle measures.** N3 11 Hz spindle density, duration, FWHM, amplitude, ISA, and chirp in HC, SCZ, and BP. BP vs HC and BP vs SCZ comparisons are shown.

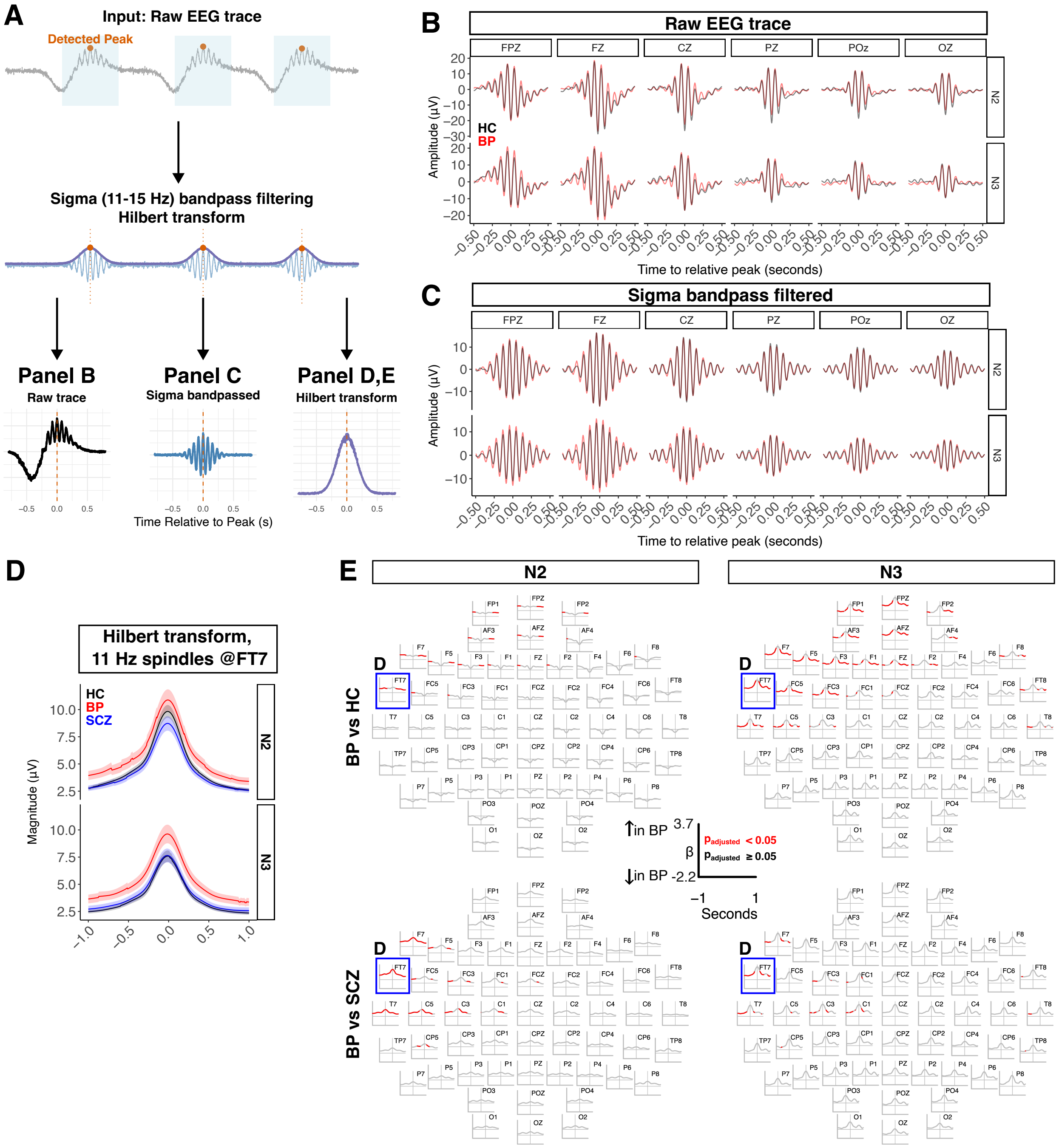


**Supplementary Figure 6: Peak-locked 11 Hz spindle morphology reveals increased background slow sigma activity in BP.** A) Schematic of spindle detection, peak-locking, bandpass filtering, and Hilbert transform. B) Raw traces and C) sigma bandpass filtered traces of averaged peak-locked 11 Hz spindles across N2 and N3 in HC (black) and BP (red) for six midline channels. D) Peak-locked spindle morphology after sigma bandpass filtering and Hilbert transform, in HC (black), BP (red), and SCZ (blue); shaded areas indicate $\pm 1$ SD. E) Topographic comparisons of BP vs HC and BP vs SCZ effect sizes in Hilbert transformed peak-locked spindles in N2 and N3. Red segments indicate adjusted p-value $< 0.05$.

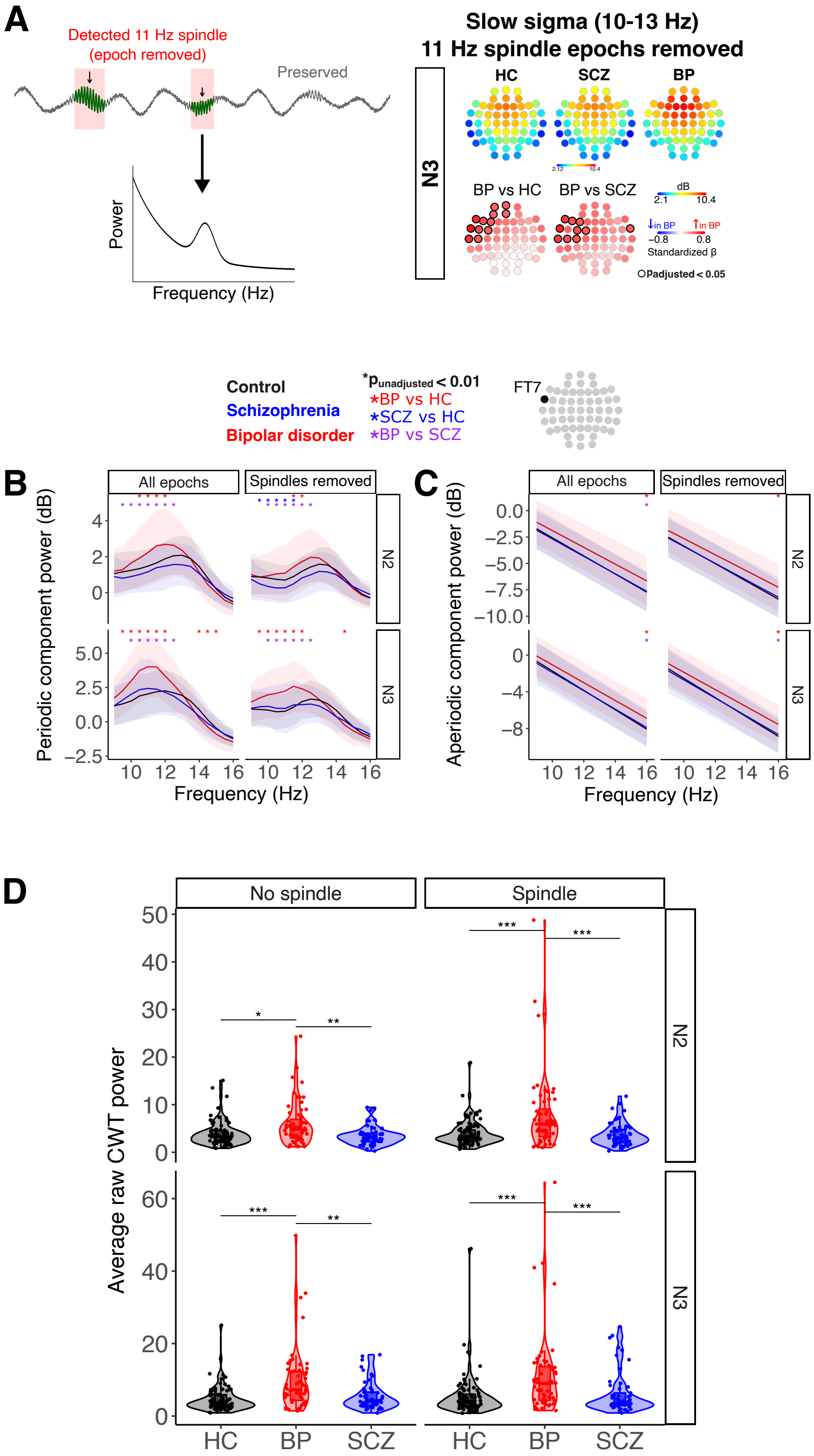



**Supplementary Figure 7: Elevated slow sigma power and mean wavelet coefficient power in non-spindle epochs in BP relative to HC and SCZ.** A) Effect of removing spindle-containing epochs on N3 slow sigma power. Left: schematic of the spindle-containing epoch removal and spectral analysis pipeline. Right: topoplots of average N3 slow sigma power after 11 Hz spindle-containing epoch removal and group-by-group comparisons. B) IRASA periodic component power and C) aperiodic component power in

*(Caption continues on the next page.)*

**Supplementary Figure 7 (continued).**

the sigma range (9-16 Hz) for HC (black), BP (red), and SCZ (blue). Asterisks denote nominal p-value $< 0.01$ for a given comparison at FT7. D) Average raw CWT power for all three groups in N2 and N3 across epochs without detected spindles (left) or spindle-only epochs (right). Asterisks denote FDR-adjusted p-values for between-group comparisons adjusted for age and sex for FT7. *$p < 0.05$, **$p < 0.01$, ***$p < 0.001$.

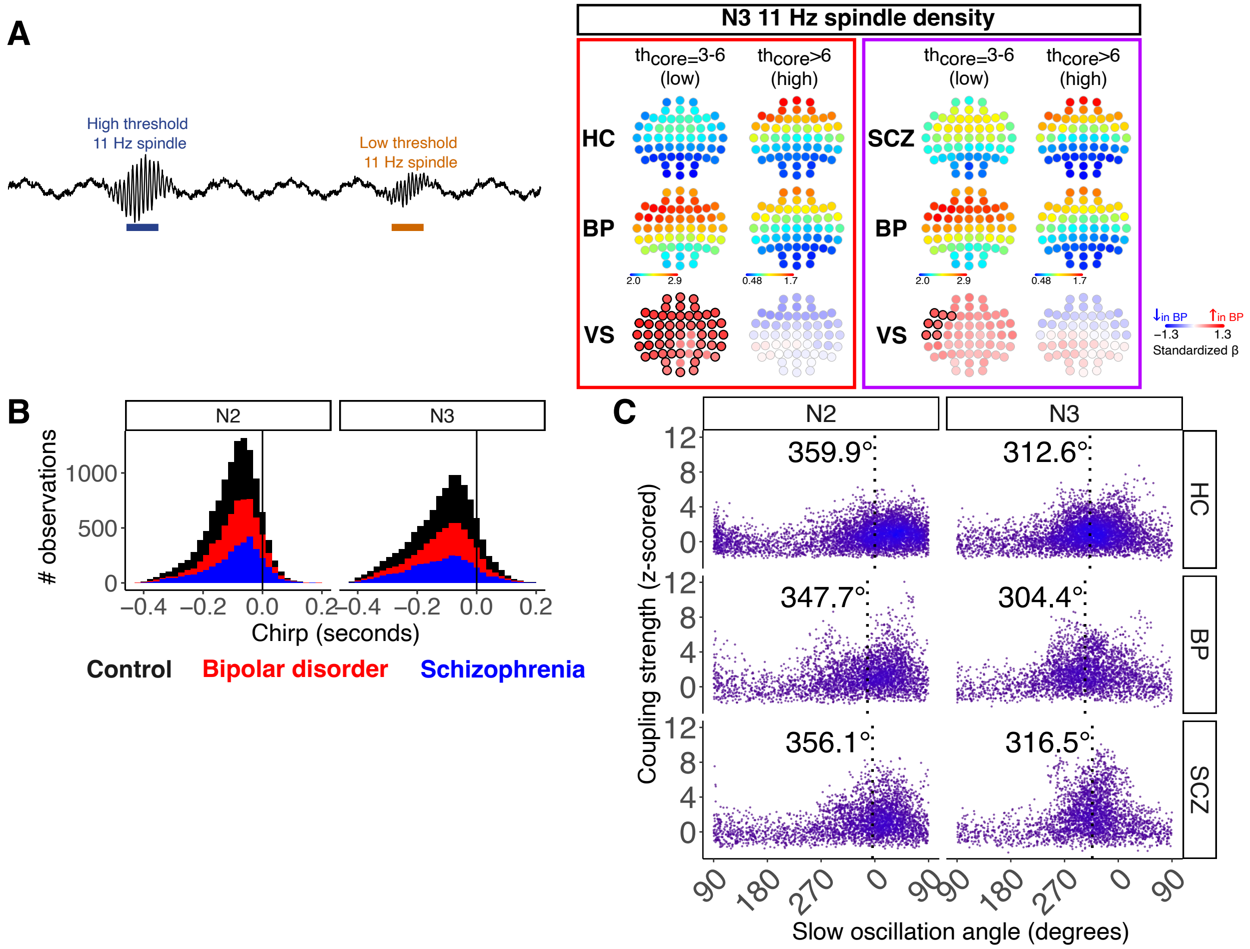



**Supplementary Figure 8: Low threshold 11 Hz spindles share characteristics with default threshold-detected spindles.** A) Low- and high-threshold N3 11 Hz spindle densities. Topoplots of N3 11 Hz spindle density for each threshold, compared across diagnostic groups. B) Distribution of spindle chirp for low threshold 11 Hz spindles detected in all channels in HC (black), BP (red), and SCZ (blue) in N2 and N3. C) N2 and N3 spindle coupling angle versus coupling strength in HC, BP, and SCZ. Each point represents a channel from one individual. Dotted vertical line indicates the median spindle/SO coupling angle.

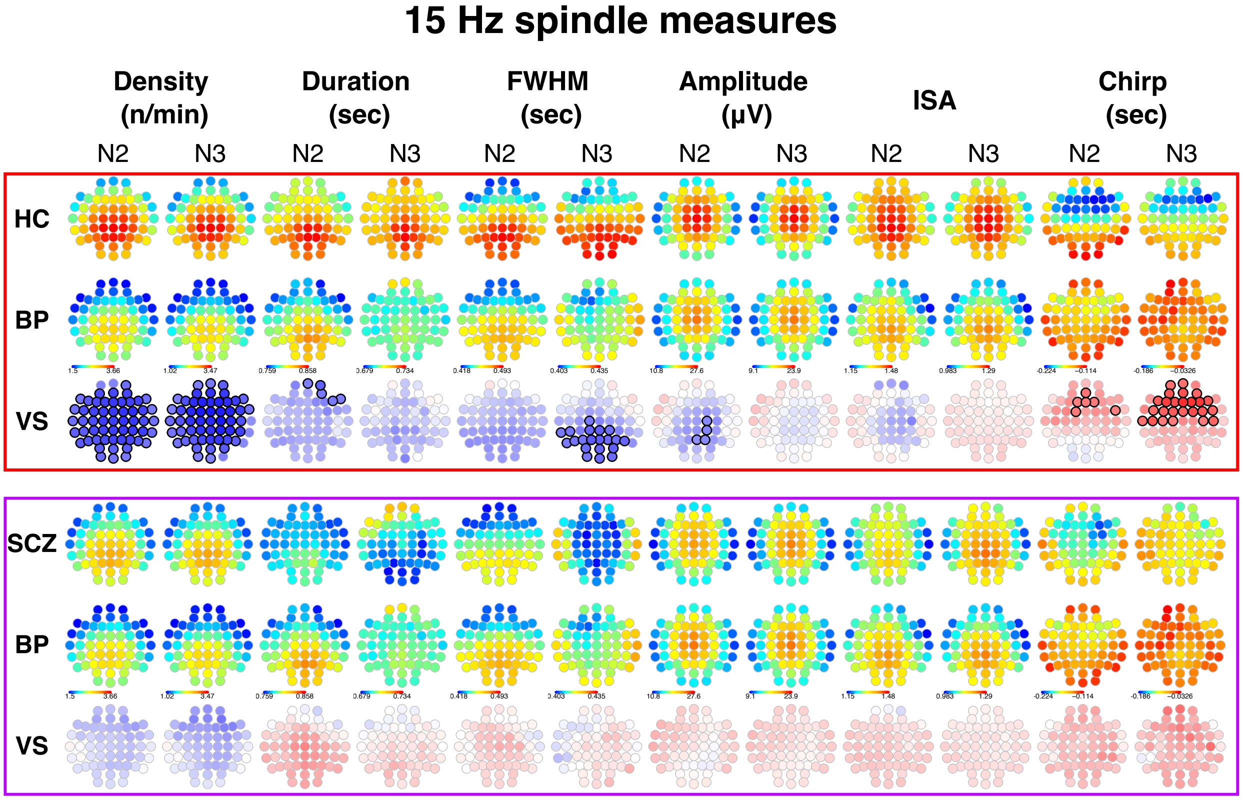


**Supplementary Figure 9: N2 and N3 15 Hz fast spindle measures in HC, BP, and SCZ.** N2 (top) and N3 (bottom) 15 Hz spindle density, duration, FWHM, amplitude, ISA, and chirp in HC, SCZ, and BP. BP vs HC and BP vs SCZ comparisons are shown.

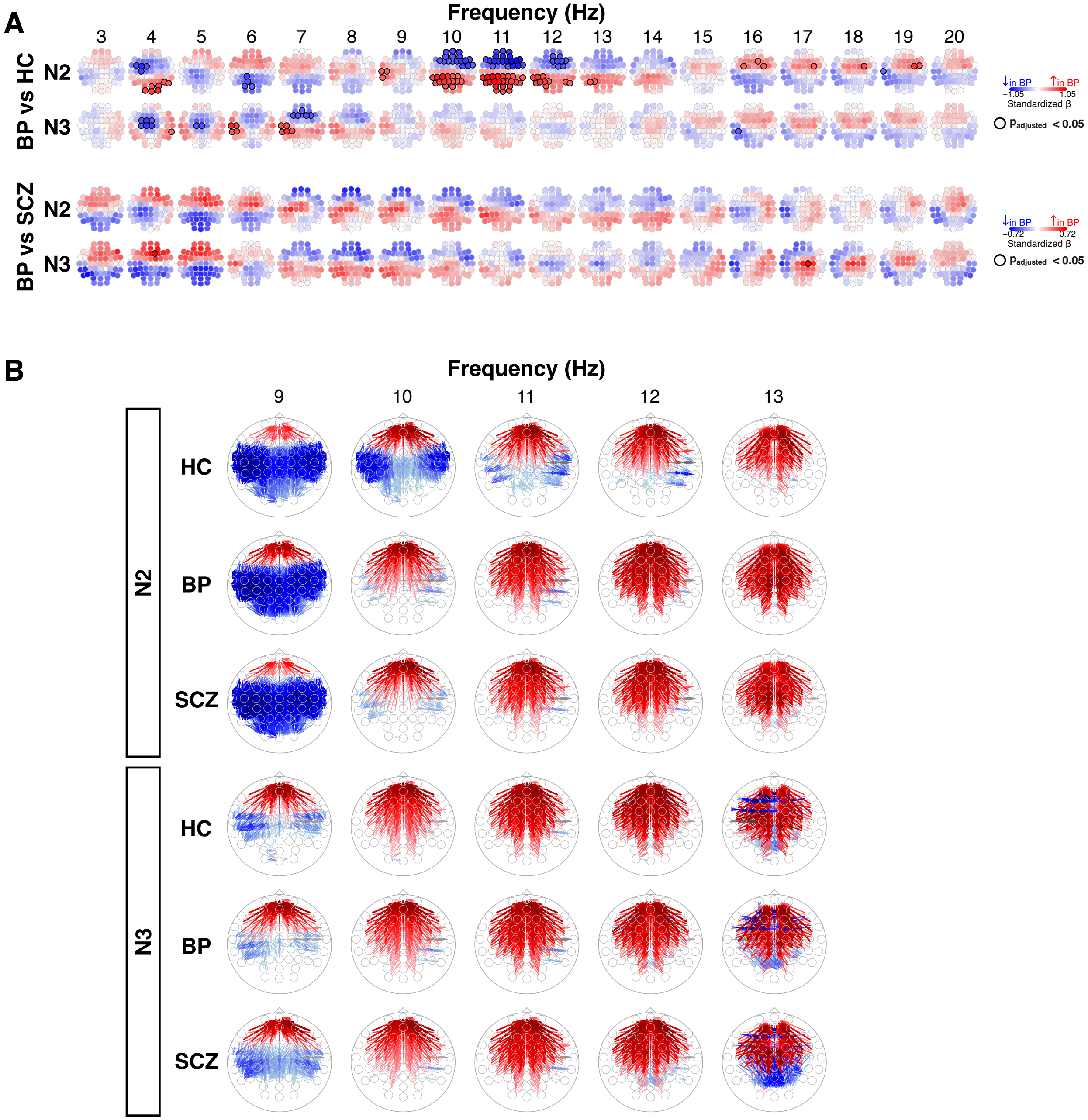


**Supplementary Figure 10: Hyperconnectivity as measured by PSI in BP compared to HC but not to SCZ.** A) Topoplots of net PSI comparisons in BP vs HC (top two rows) and BP vs SCZ (bottom two rows) in N2 and N3. B) Pairwise inter-channel PSI from 9-13 Hz in N2 and N3 for HC, BP, and SCZ.

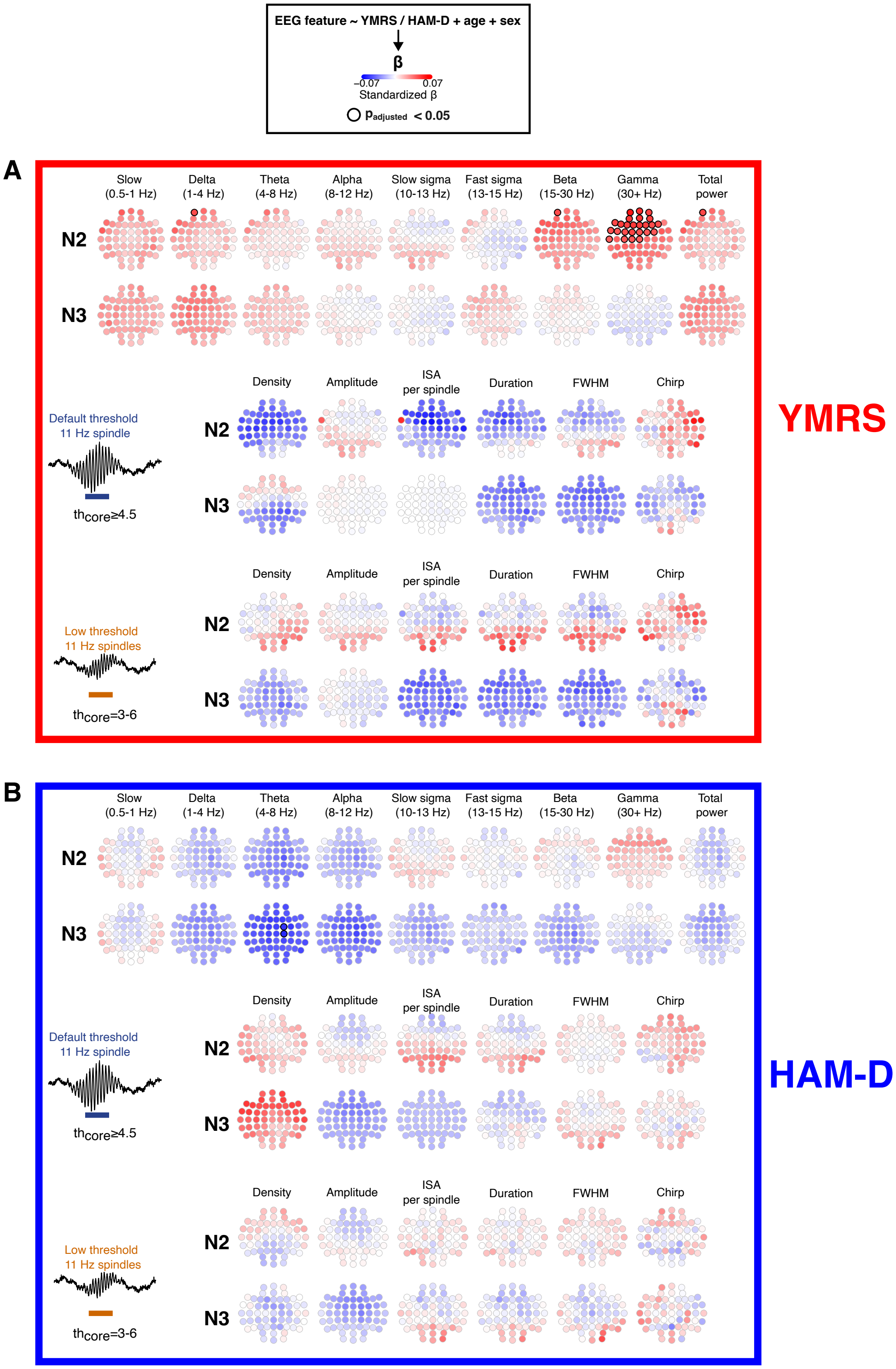


**Supplementary Figure 11: Clinical mood state does not account for the slow sigma or 11 Hz spindle signature in BP.** Within BP patients, association of A) YMRS and B) HAM-D-17 scores with band power, default spindle measures, and low threshold spindle measures in N2 and N3.

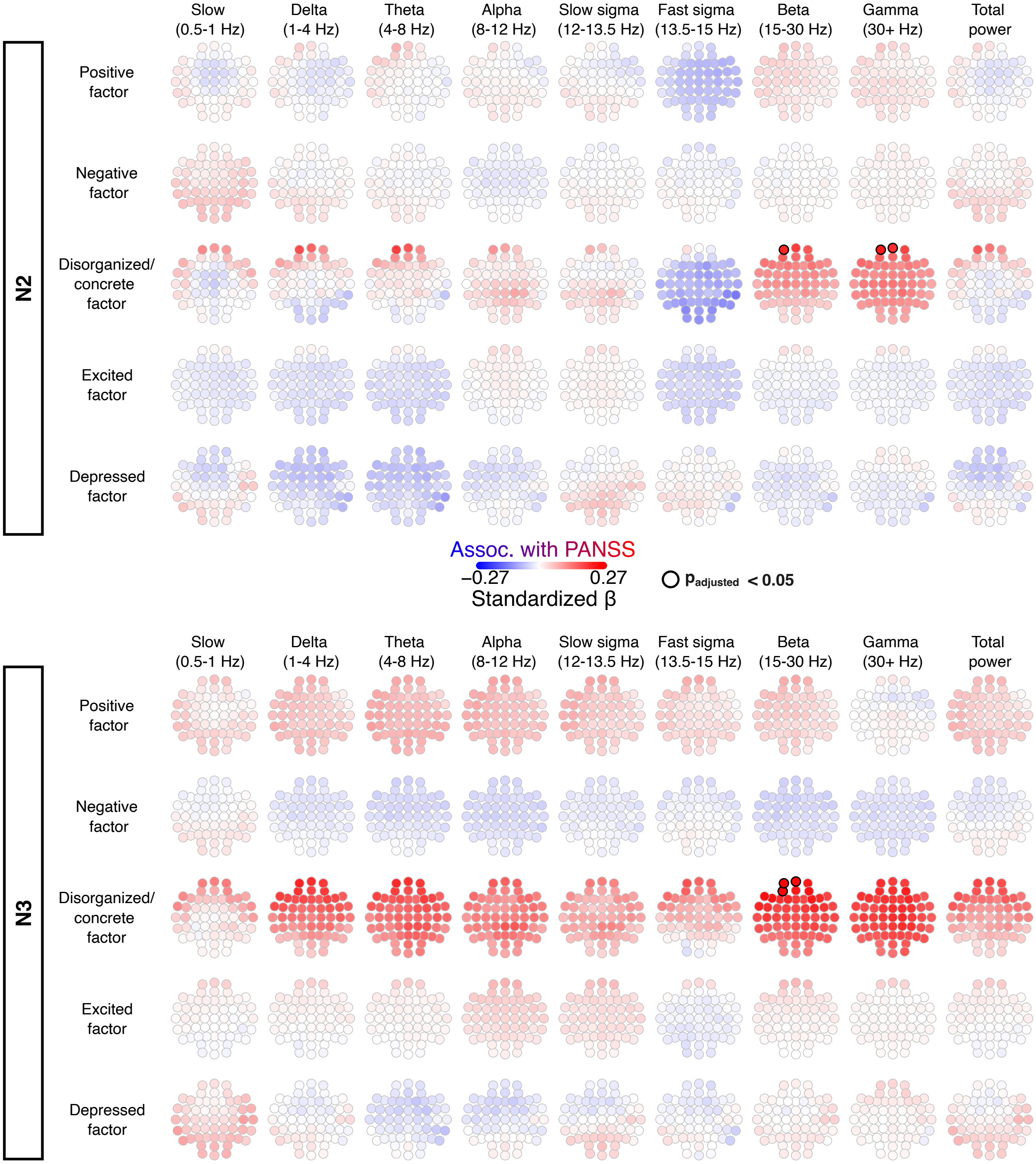


**Supplementary Figure 12: Psychotic symptomatology does not account for slow sigma signature in BP.** Within BP, association of each of the five-factor PANSS subscales with band power in N2 and N3.

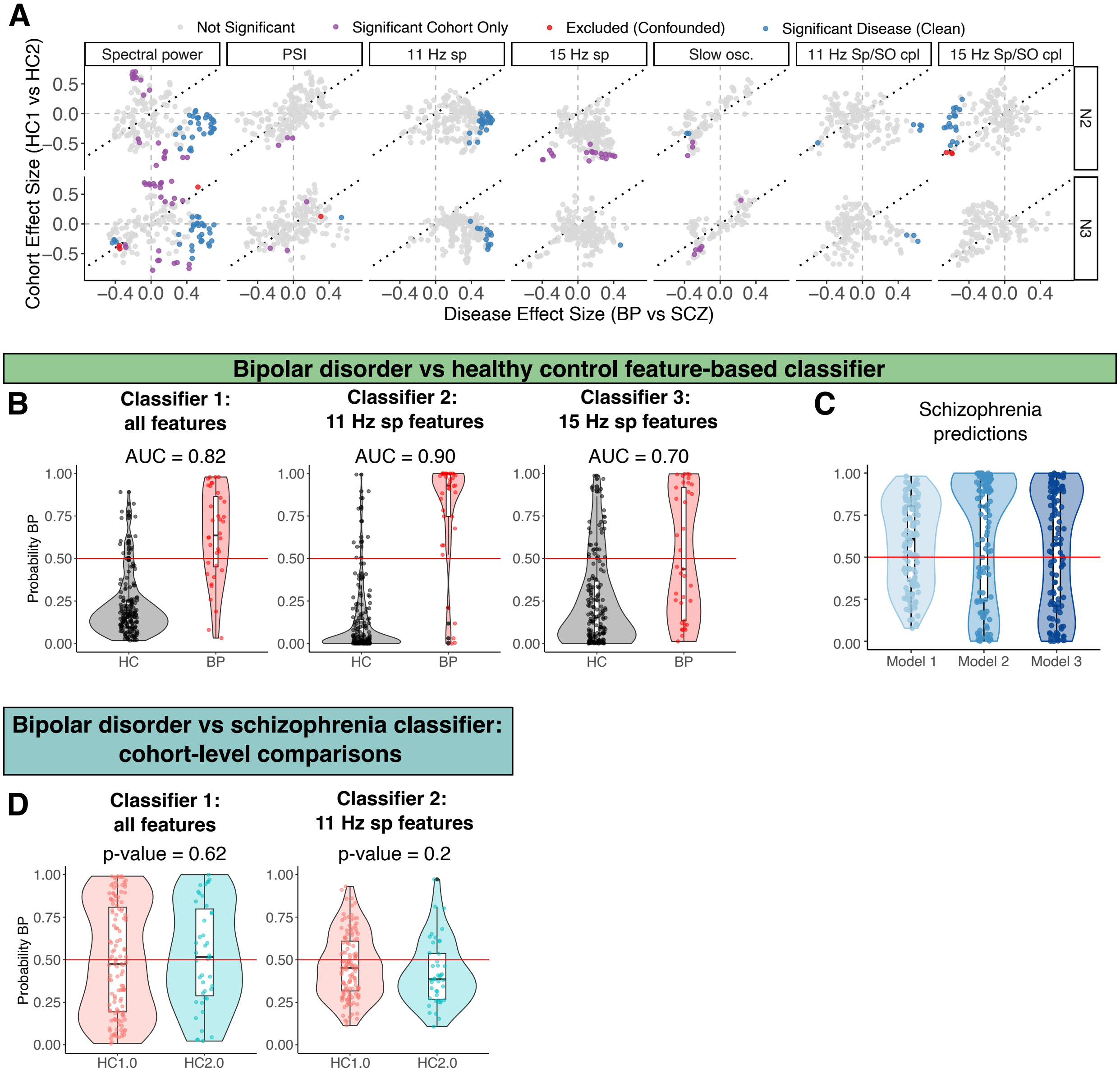


**Supplementary Figure 13: Feature-based classifiers identify 11 Hz spindle measures as sufficient for distinguishing BP from HC.** A) Standardized disease effect sizes (BP vs SCZ) plotted against cohort effect sizes (HC vs HC, GRINS1.0 and 2.0) across seven categories of EEG features across N2 and N3. Each point represents the mean of an EEG feature in one of ten channel regions (e.g., frontal, central, occipital, etc.; see Methods for more details). Gray points show features without significant disease- or cohort-level effect. Purple points show features with cohort-level significant effects and blue points are those with disease-level significance. Significance was defined as FDR-adjusted p-value $< 0.05$. Red points show features with disease-level significance that were excluded due to a cohort-level effect in the same direction (see Methods). B) Predicted P(bipolar disorder) for held-out HC and BP patients, from classifiers trained on the primary BP and HC analysis set using all disease significant features (left), 11 Hz spindle features (middle), or 15 Hz spindle features (right). C) P(bipolar disorder) for SCZ patients across the three classifiers described in B. D) P(bipolar disorder) for held-out HC in GRINS1.0 and 2.0 from classifiers trained on the primary BP and SCZ analysis set using all significant features (left) or 11 Hz spindle features only (right).

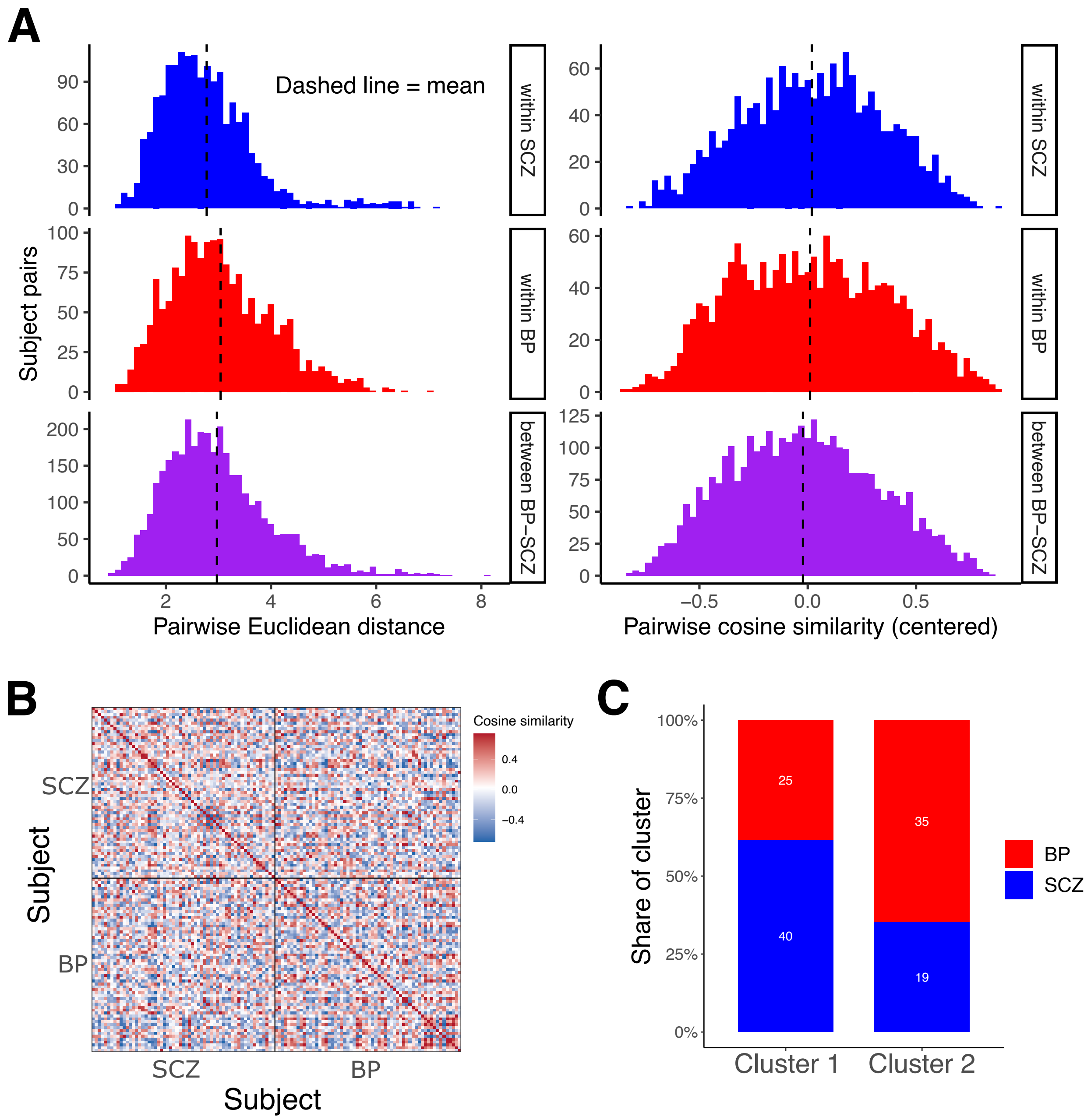



**Supplementary Figure 14: Frozen zero-shot SleepFM embeddings do not separate BP and SCZ.** A) Distributions of pairwise Euclidean distance (raw embeddings; left) and cosine similarity (mean-centered embeddings; right) among subject pairs within SCZ (blue, top), within BP (red, middle), and between BP and SCZ (purple, bottom). B) Heatmap of mean-centered cosine similarity between every pair of subjects, ordered by diagnosis; black lines separate the groups. C) Composition of the two clusters from k-means clustering of unscaled embeddings, with number of BP and SCZ subjects in each clusters.

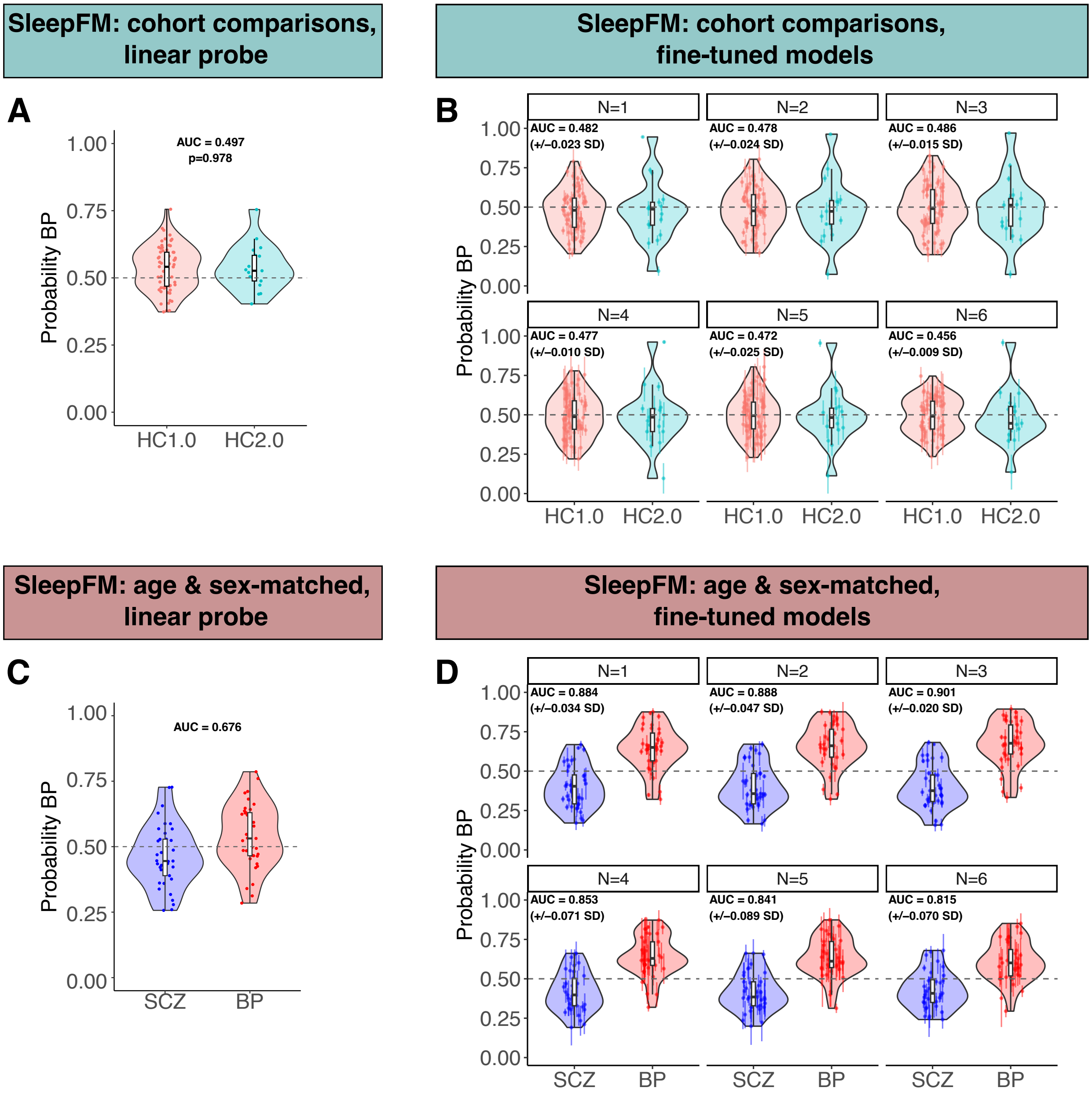



**Supplementary Figure 15: SleepFM cohort-level and demographic quality control checks.** Performance of the SleepFM frozen linear probe, trained on the primary BP and SCZ analysis set, applied to A) HC from GRINS1.0 and GRINS2.0 to check for cohort-level separation, and C) age- and sex-matched held-out BP and SCZ subjects to check for demographic effects on SleepFM predictions. Performance after progressive fine-tuning of SleepFM's six transformer layers applied to B) HCs as above in A, and D) age- and sex-matched held-out BP and SCZ subjects as above in C. For each fine-tuning depth in B and D, the models were re-initialized with 5 random seeds. Each point reflects the mean prediction across seeds, with error bars depicting SD. AUC values in B and D are averaged across seeds, with SD reported. For A and B, p-values were calculated based on a two-sided Mann-Whitney U test comparing cohorts.

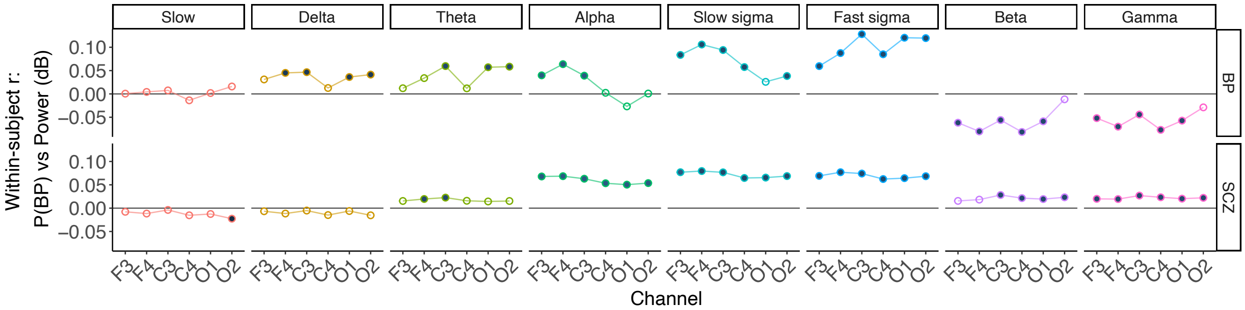


**Supplementary Figure 16: Per-window diagnostic prediction scores derived from SleepFM correlate with sigma range power.** Within-subject correlations between 5-minute window absolute band power and the same window's P(BP) as derived from the three-layer fine-tuned SleepFM model. Filled in points indicate FDR-corrected p-value $< 0.05$.

**Supplementary Table 1.** POPS automated staging agreement.

**A.** Agreement between POPS automated staging and manual staging.

| Metric | 5-stage (W/N1/N2/N3/R) | 3-stage (W/NR/R) |
| --- | ---: | ---: |
| Cohen's kappa | median 0.72 (IQR 0.66-0.77; range 0.00-0.89) | median 0.76 (IQR 0.70-0.83; range 0.00-0.95) |
| Accuracy | median 0.80 (IQR 0.77-0.85; range 0.47-0.92) | median 0.89 (IQR 0.85-0.91; range 0.55-0.97) |
| Macro-F1 | median 0.69 (IQR 0.64-0.74; range 0.33-0.85) | median 0.83 (IQR 0.78-0.88; range 0.54-0.97) |
| MCC | median 0.73 (IQR 0.68-0.78; range 0.28-1.00) | median 0.77 (IQR 0.71-0.84; range 0.31-1.00) |

**B.** Staging agreement by diagnosis.

| Diagnosis | n | 5-stage kappa | 3-stage kappa |
| --- | ---: | ---: | ---: |
| Control | 59 | 0.74 (IQR 0.70-0.79) | 0.78 (IQR 0.73-0.83) |
| Schizophrenia | 58 | 0.68 (IQR 0.62-0.74) | 0.75 (IQR 0.63-0.82) |

**C.** Difference in staging agreement, SCZ versus HC.

| Metric | SCZ − control (adj.) | SE | p |
| --- | ---: | ---: | ---: |
| 5-stage kappa | -0.090 | 0.022 | <0.001 |
| 3-stage kappa | -0.070 | 0.024 | 0.005 |

**Supplementary Table 2.** Stage-by-stage POPS performance.

**A.** Stage-by-stage POPS performance.

| Stage | n | F1 | Precision | Recall |
| --- | ---: | ---: | ---: | ---: |
| W | 117 | 0.85 | 0.89 | 0.87 |
| N1 | 113 | 0.25 | 0.43 | 0.17 |
| N2 | 116 | 0.85 | 0.90 | 0.83 |
| N3 | 114 | 0.86 | 0.82 | 0.97 |
| R | 113 | 0.74 | 0.66 | 0.95 |

**B.** Stage-by-stage POPS performance by diagnosis.

| Diagnosis | Stage | n | F1 | Precision | Recall |
| --- | --- | ---: | ---: | ---: | ---: |
| Control | W | 59 | 0.85 | 0.88 | 0.87 |
| Control | N1 | 59 | 0.30 | 0.47 | 0.23 |
| Control | N2 | 59 | 0.88 | 0.91 | 0.86 |
| Control | N3 | 59 | 0.89 | 0.87 | 0.98 |
| Control | R | 59 | 0.76 | 0.67 | 0.94 |
| Schizophrenia | W | 58 | 0.85 | 0.91 | 0.86 |
| Schizophrenia | N1 | 54 | 0.18 | 0.41 | 0.11 |
| Schizophrenia | N2 | 57 | 0.79 | 0.88 | 0.73 |
| Schizophrenia | N3 | 55 | 0.81 | 0.72 | 0.95 |
| Schizophrenia | R | 54 | 0.70 | 0.60 | 0.97 |

**C.** Stage-by-stage difference in POPS performance, SCZ versus HC.

| Stage | F1 (SCZ−CON) | F1 p | Prec (SCZ−CON) | Prec p | Recall (SCZ−CON) | Recall p |
| --- | ---: | ---: | ---: | ---: | ---: | ---: |
| W | -0.014 | 0.560 | -0.007 | 0.847 | -0.009 | 0.678 |
| N1 | -0.118 | <0.001 | -0.089 | 0.017 | -0.121 | <0.001 |
| N2 | -0.093 | <0.001 | -0.058 | 0.017 | -0.111 | <0.001 |
| N3 | -0.136 | <0.001 | -0.172 | <0.001 | -0.088 | 0.023 |
| R | -0.061 | 0.035 | -0.097 | 0.007 | -0.007 | 0.853 |

**Supplementary Table 3.** Medication use among BP patients.

| Medication | BP on medication | BP off medication |
|---|---:|---:|
| Lithium | 25 | 35 |
| Valproic acid (VPA) | 29 | 31 |
| Olanzapine | 21 | 39 |
| Quetiapine | 25 | 35 |
| Benzodiazepine | 22 | 38 |

**Supplementary Table 4.** Frozen zero-shot SleepFM embedding distances.

**A.** Pairwise distances between frozen SleepFM subject embeddings.

| Pair | n pairs | Euclidean (mean) | Euclidean (SD) | Cosine (mean) | Cosine (SD) |
|---|---:|---:|---:|---:|---:|
| within SCZ | 1711 | 2.777 | 0.92 | 0.019 | 0.324 |
| within BP | 1770 | 3.042 | 0.971 | 0.011 | 0.356 |
| between BP-SCZ | 3540 | 2.972 | 0.988 | -0.022 | 0.339 |

**B.** Permutation test for between- versus within-group embedding separation.

| Metric | Observed | Null mean | Null SD | p |
|---|---:|---:|---:|---:|
| Euclidean (raw) | 0.062 | -1.33e-5 | 0.013 | 0.002 |
| Cosine (centered) | 0.037 | 3.45e-5 | 0.008 | 0.002 |
